# SERCA2 is essential for mouse spermatocyte meiosis and male fertility by safeguarding Ca^2+^ homeostasis and Fe^2+^ metabolism

**DOI:** 10.64898/2026.12.01.770677

**Authors:** Shijue Dong, Hongyu Wang, Anqi Liu, Yang Zhou, Jingyan Yu, Meng Zou, Louxing Wang, Qingxin Wang, Xiaoli Wei, Xuhui Zeng, Xiaoning Zhang

## Abstract

Calcium (Ca^2+^) homeostasis underpins a wide spectrum of cellular physiological processes, yet its precise role in spermatocyte meiosis remains poorly understood. Here, we identify the endoplasmic reticulum calcium pump SERCA2 (encoded by *Atp2a2*) as the predominant SERCA isoform expressed in human and mouse spermatocytes. Using a Stra8Cre-driven conditional-knockout mouse model, we demonstrate that SERCA2 ablation in spermatocytes impairs the Ca^2+^ pump’s ability and store-operated Ca^2+^ entry, and thus disrupts Ca^2+^ homeostasis and compromises DNA repair and crossover formation, ultimately resulting in azoospermia. Integrated readouts from chemical and genetically encoded Ca^2+^ indicators reveal concurrent Ca²⁺ and Fe²⁺ dyshomeostasis, with disrupted spatial distribution and abundance balance between these two ions. Mutant spermatocytes display disrupted Fe²⁺ metabolism stemming from defective iron storage-mobilization machinery, accompanied by progressive ferroptosis driven by aberrant lipid metabolism. Accordingly, altered phosphorylation of kinases and meiotic proteins may participate in this cascade. Mechanistically, augmented NCOA4-FTH1-dependent Fe^2+^ release and inactivation of the NRF2-GPX4 axis are likely central drivers of meiotic failure, and pharmacological blockade of ferroptosis effectively rescues spermatocyte developmental defects. Collectively, our study establishes SERCA2 as a key molecule governing Ca^2+^ homeostasis and Fe^2+^ metabolism, and highlights its indispensable role in governing spermatocyte fate and male fertility.

## Introduction

Calcium (Ca^2+^) homeostasis/signaling is engaged in the regulation of virtually every physiological process, from the rapid modulation of enzyme activity and ion-channel gating, as well as muscle contraction and hormone secretion, to the longer-term, gene-expression-dependent programs that govern cell growth, division, differentiation and death (*1, 2*). Under resting conditions, the cytosolic Ca²⁺ concentration is maintained at approximately 100 nM, whereas the Ca²⁺ stores of mitochondria and the endoplasmic reticulum (ER) reach roughly 200 nM and 1 mM, respectively, and the extracellular Ca²⁺ concentration is as high as 2 mM (*3–5*). These compartment-specific Ca²⁺ levels are jointly sustained by an array of so-called "Ca²⁺ toolkits", comprising plasma-membrane Ca²⁺ channels, Ca²⁺ ATPase pumps and Na⁺/Ca²⁺ exchangers, together with cytoplasmic Ca²⁺-binding buffers within the cellular microenvironment (*6*). The homeostatic control of Ca²⁺ encompasses its binding and uptake, transport and subcellular distribution, release, refilling, recycling and extrusion; it is through the tight coordination of these operations that Ca²⁺ exerts its broad physiological functions (*4*). Nevertheless, research on this topic has long been centered on excitable cells. Accumulating evidence demonstrates that Ca^2+^ signaling/homeostasis are of vital importance in non-excitable cells, including spermatogenic cells, and that their perturbation is implicated in the development of multiple diseases including male infertility (*7, 8*).

Emerging evidence ties Ca²⁺ homeostasis to spermatogenesis and sperm function and highlights that it might serve as a potential clinical target in male infertility (*9, 10*). Ultrastructural studies in zebrafish and sterlet have revealed stage-dependent changes in the subcellular distribution of Ca^2+^ deposits during spermatogenesis, with the proportion of Ca^2+^-positive area increasing from early to late germ-cell stages in sterlet (*11, 12*). The characteristic expression or distribution of Ca²⁺ and its regulatory proteins throughout spermatogenesis point to an important regulatory role for Ca²⁺ signaling in this process (*13, 14*). Treating mice with the Ca²⁺ channel inhibitors such as flunarizine, nifedipine and ethosuximide cause spermatogenesis to become disordered or even arrested, indirectly providing evidence that Ca²⁺ homeostasis regulates spermatogenesis (*15, 16*). More definitive evidence comes from studies of *Orai1*- and *Tmem203*-knockout (KO) mice, in which the loss of these genes was found to impair the development of haploid spermatids, ultimately resulting in male infertility (*17, 18*). Nevertheless, the role of Ca²⁺ signaling/homeostasis in the meiotic program that generates haploid male gametes has remained largely unexplored and underappreciated until recently.

Meiosis constitutes one of the most intricate phases of spermatogenesis, involving a series of well-orchestrated events, including programmed DNA double-strand break (DSB) formation and repair, homologous chromosome pairing, synapsis, homologous recombination, and crossover establishment, that unfold as spermatogenic cells undergo successive morphological transitions and remodeling from the preleptotene (PL), leptotene (L), zygotene (Z), pachytene (P), through to diplotene (D) stages (*19*). Accordingly, identifying the factors and underlying mechanisms that drive the initiation of meiosis and each of its individual steps has long been a central question in this field. Previous studies have largely focused on nuclear meiotic regulators such as synaptonemal complex components and DSB-repair proteins (*20*). Nevertheless, how plasma membrane proteins, cytoplasmic microenvironment, particularly Ca^2+^ homeostasis, modulate meiotic progression remains incompletely understood.

We selected the sarco(endo)plasmic reticulum Ca²⁺-ATPase 2 (SERCA2) as a core molecular target to clarify how ER-derived Ca²⁺ homeostasis modulates spermatocyte developmental fate and governs meiotic progression. SERCA2, a member of the SERCA family, functions as an ER Ca²⁺ pump that translocates Ca²⁺ via reversible conformational switching. In its high-affinity E1 state, SERCA2 binds cytosolic free Ca²⁺ to form the E1–Ca²⁺ complex and transitions to the low-affinity E2 state, releasing Ca²⁺ into the ER lumen. Repeated cycling of this reaction maintains the physiological Ca²⁺ gradient between the cytosol and ER lumen (*7*). Conventionally, SERCA2 deficiency is believed to trigger cellular cytotoxicity primarily via cytosolic Ca^2+^ overload and sustained ER stress (*21*). However, whether meiotic defects stem from specific toxic Ca²⁺ accumulation, or impaired Ca²⁺ signaling and recycling functions during spermatogenesis, remains unclarified.

Here, we identified SERCA2 as the predominantly expressed Ca²⁺-ATPase isoform in human and mouse spermatocytes. Using a *Stra8Cre*-mediated conditional knockout (sKO) strategy, we specifically deleted exons 7 and 8 of *SERCA2* (encoded by *Atp2a2*) in postnatal A1-type spermatogonia and established a germ cell-specific SERCA2 KO mouse model. Phenotypically, SERCA2 ablation severely impairs meiotic DSB repair and crossover formation, disrupts ordered meiotic progression, and induces progressive spermatocyte loss, ultimately leading to azoospermia and male infertility. Multi-omics profiling further exhibited that SERCA2 deficiency dynamically remodels ER stress adaptation, meiotic transcriptional and protein modification networks, iron metabolism and Ca^2+^-dependent kinase activity during spermatogenesis. Mechanistically, SERCA2 depletion disrupted ER Ca²⁺ recycling, thereby collapsing spermatocyte-stage-specific Ca²⁺ homeostasis, further disturbing Fe²⁺ storage and antioxidant balance via the NCOA4–FTH1 and NRF2–GPX4 dual regulatory axes, and eventually triggering spermatocyte ferroptosis. Our findings underscore indispensable roles of SERCA2 in orchestrating meiotic progression and safeguarding male fertility by manipulating Ca²⁺ homeostasis directly and Fe²⁺ metabolism indirectly.

## Results

### SERCA2 safeguards Ca^2+^ homeostasis in mouse spermatocytes

To explore SERCA2 function in male germ cells, we first profiled its testicular expression. SERCA2 was abundant in the testes, peaking at postnatal weeks 2–3 (Supplementary Fig.1A, B). Next, germ cells at various developmental stages from wild-type were isolated by the Hoechst33342 staining based flow cytometry to investigate the *Serca* family genes mRNA levels. *Serca2* showed higher expression than *Serca1* and *Serca3* across most spermatogenic cells (Supplementary Fig.1C). Immunostaining confirmed predominant cytoplasmic SERCA2 localization in spermatogonia and spermatocytes from mouse and human testes (Supplementary Fig.1D-G). Next, to dissect the physiological role of SERCA2 in spermatogenesis and male fertility, we generated a germ-cell-specific *Serca2* KO mouse model by deleting exons 7 and 8 using the Stra8Cre–LoxP system (Fig. 1A, B). In this Stra8Cre line, Cre expression begins in early-stage spermatogonia at postnatal day 3 (P3) and persists through the PL spermatocyte stage (*22*). We obtained Serca2^fl/fl; Stra8Cre mice, which enable conditional *Serca2* deletion specifically in differentiated spermatogonia and their progeny. Efficient SERCA2 ablation in testis was verified by western blot (Fig.1C). We referred to these mice as “SERCA2-sKO or sKO” mice and their littermate controls (Ctrl) in the later section. Considering the critical role of SERCA2 in pumping cytosolic Ca^2+^ back into the ER (*7*), we first comprehensively assessed Ca^2+^ signaling and homeostasis in spermatocytes from SERCA2-sKO and Ctrl mice. Testicular cells stained with Calbryte™ 520 AM, a Ca^2+^ indicator, in HBSS buffer were measured with a microplate reader for their Ca^2+^ responses to the SERCAs inhibitor thapsigargin (Tg) and the non-specific Ca^2+^ ionophore ionomycin (Ion), to evaluate Ca^2+^ pump function. Testicular cells from sKO mice exhibited markedly attenuated Ca²⁺ responses relative to Ctrls (Fig.1D, Supplementary Fig.2A). This effect was further verified under nominally extracellular Ca²⁺-free conditions (Supplementary Fig.2B, C). Following Ca^2+^ addback, ER Ca²⁺ depletion in sKO cells triggered enhanced store-operated Ca²⁺ entry (SOCE), producing a faster and larger rise in cytosolic Ca^2+^ (Fig.1E). To further determine whether this effect was spermatocyte-specific, we used single-cell Ca²⁺ imaging to analyze the Ca²⁺ response of spermatocytes to Tg stimulation, confirming that Ca²⁺ signaling was indeed impaired in sKO spermatocytes. This was verified in two independent settings: cells loaded with an exogenous Ca^2+^ indicator (Fig. 1F, G) and spermatocytes intrinsically expressing the genetically encoded Ca^2+^ probe GCaMP6f (Supplementary Fig. 2D). Loss of SERCA2 activity is linked to intracellular Ca^2+^ overload and cytotoxic cell death (*23*). Intriguingly, in SERCA2 sKO mouse spermatocytes, flow cytometric analysis using the Ca²⁺ probes Indo-1-AM and Calbryte™ 520 AM revealed no significant elevation of cytosolic Ca^2+^ in c-KIT⁺ spermatogonia (Fig.1H) or PL–P-stage spermatocytes at P14 (Fig.1I, J). Ca^2+^ significant overload phenomenon only emerged in late spermatocytes at P21, as evidenced by population-based Ca^2+^ detection (Fig.1K) and single-cell Ca^2+^ imaging examinations (Fig.1L, M and Supplementary Fig. 2E, F), and was accompanied by reduced ER Ca^2+^ store filling (Fig. 1N) and increased mitochondrial Ca^2+^ levels (Fig. 1O). Collectively, these findings reveal a stage-dependent requirement wherein SERCA-mediated Ca^2+^ recycling is critical at the early stage, while both Ca^2+^ recycling and resting Ca^2+^ homeostasis are required for late spermatocytes.

**Fig. 1.**
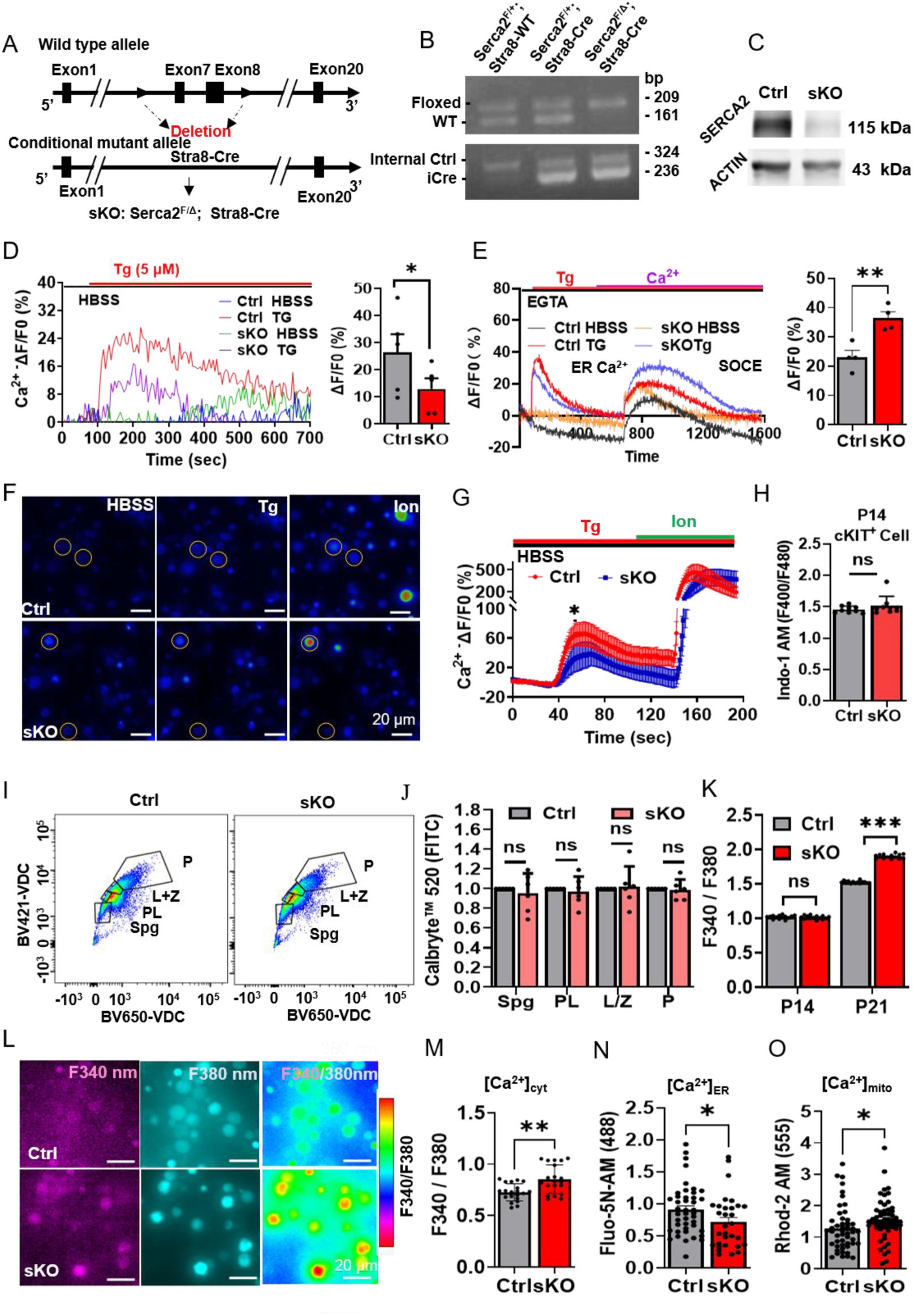
SERCA2 regulates Ca²⁺ homeostasis in spermatocytes. A, Schematic of Stra8Cre-mediated deletion of exons 7 and 8 of Serca2. B, Genotyping of the floxed Serca2 and Stra8-Cre alleles C, Western blot validation of Serca2 deletion. D, Ca²⁺ responses to Tg (*n =* 5). E, store-operated Ca²⁺ entry (SOCE) measurement in P14 testicular cells after Tg-induced ER Ca²⁺ depletion and Ca²⁺ re-addition (n=4). F, G, Representative Ca²⁺ fluorescence images and response curves of Ctrl and sKO spermatocytes following sequential Tg and Ion treatment. Yellow circles indicate spermatocyte cells on the basis of their large, spherical morphology and apparent cell diameter greater than 14 μm. H, Basal Ca²⁺ levels in testicular cells at P14 c-KIT⁺ cells (*n* = 9). I, J, Representative flow cytometry profiles of testicular germ cell populations and basal Ca²⁺ levels in the indicated populations at P14 (*n* = 6). Spg, spermatogonia; PL, preleptotene; L/Z, leptotene/zygotene; P, pachytene. K, Basal Ca²⁺ levels in testicular cells at P14 and P21 (*n* = 14). L, M, Representative Fura-10 fluorescence images (L) and cytosolic Ca²⁺ levels (M) in P21 spermatocytes. Ctrl: *n=*18 cells; sKO: *n=*21 cells. N, O, endoplasmic reticulum (N, Ctrl: *n=*43 cells; sKO: *n=*31 cells) and mitochondrial (O, Ctrl: *n=*49 cells; sKO: *n=*45 cells) Ca²⁺ levels in P21 spermatocytes measured using Fluo-5N AM and Rhod-2 AM, respectively. Data are presented as mean ± SEM.

### SERCA2 is required for spermatogenesis and male fertility

Since SERCA2 governs Ca^2+^ homeostasis in spermatocytes, we next asked whether this Ca^2+^ dyshomeostasis further disrupts spermatogenesis and male fertility. Fertility assessment showed that SERCA2 sKO males did not produce any offspring over a 6-month mating period (Fig.2A). Although these sKO mice maintained normal body weight and appeared healthy, their testes were smaller than those of Ctrls (Fig.2B, C). To define the basis of this sterility, we performed histological analyses of the reproductive tract. Adult sKO testes exhibited a marked reduction in spermatogenic cells alongside prominent vacuolization, and no mature spermatozoa were detected in the cauda epididymis (Fig.2D). Interestingly, PNA staining identified haploid cells in adult sKO testes (Fig.2E, F). Nevertheless, these cells exhibited defective spermiogenesis and were undergoing cell death (Supplementary Fig.3A, B and Fig.2 G, H). Targeted immunofluorescence (IF) for germ-cell markers, DDX4 (pan-germ cells), LIN28A (undifferentiated spermatogonia), and SYCP3 (spermatocytes), further revealed a marked reduction in DDX4⁺ and SYCP3⁺ cells in sKO testes, while LIN28A⁺ spermatogonia were spared, indicating that the defect originates from abnormal spermatocyte development rather than spermatogonia (Fig. 2I, J). The increased abundance of GATA4⁺ Sertoli cells may represent a compensatory response to testicular atrophy (Fig. 2K). Together, these data underscore the indispensable roles of SERCA2 in spermatogenesis and male fertility.

**Fig. 2.**
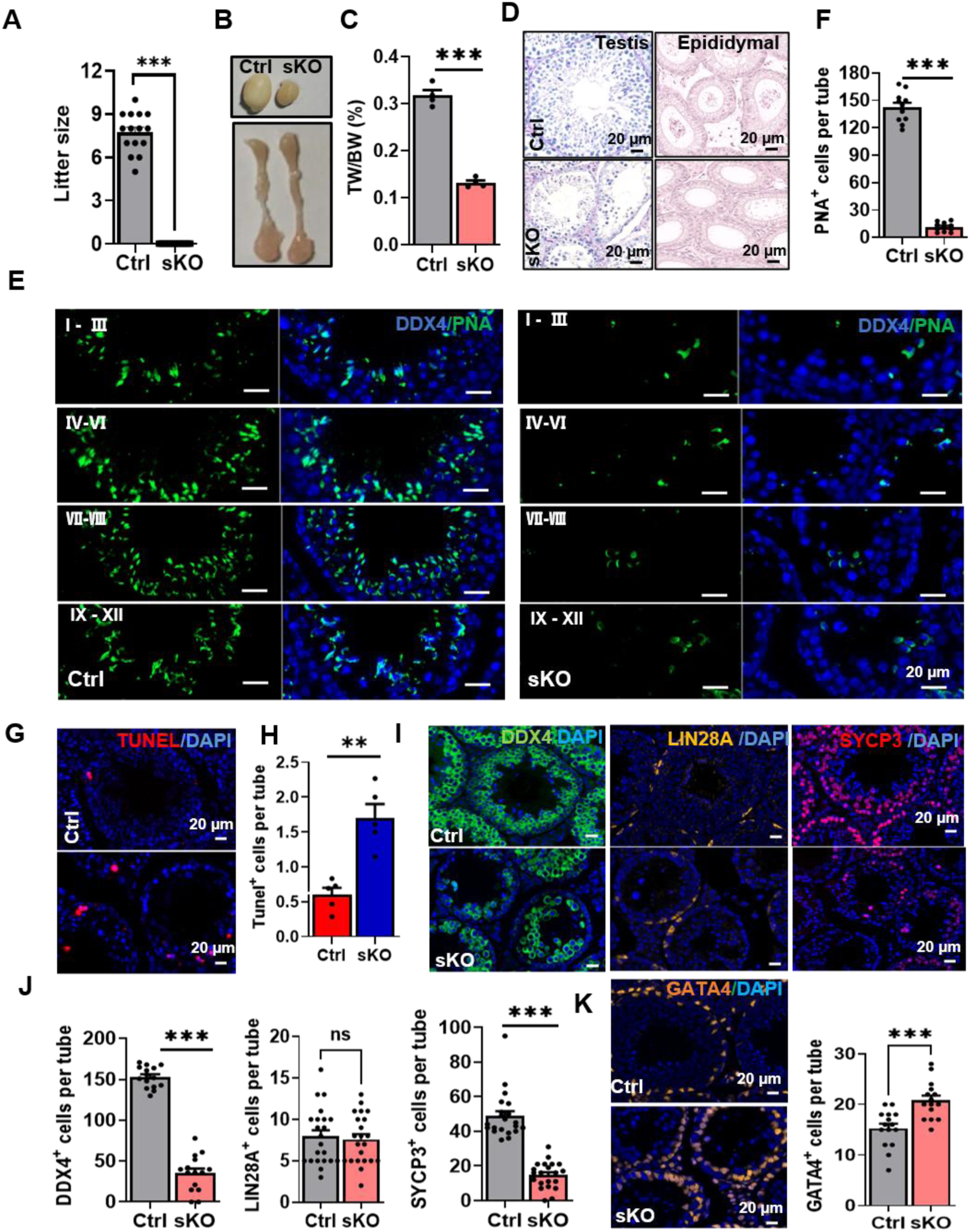
Germ cell-specific deletion of Serca2 causes spermatogenic failure and male sterility. A, Litter size from fertility assays of Ctrl and sKO males (*n* = 15). B, C, Gross morphology and testis-to-body weight ratios (TW/BW) of adult Ctrl and sKO mice (*n* = 4). D, Periodic acid–Schiff (PAS) staining of testes and Hematoxylin and eosin (H&E) staining of epididymides. E, F, PNA staining at seminiferous epithelial stages and quantification of PNA positive cells per tubule (*n* = 11 tubules). G, H, TUNEL staining and quantification in adult testes. I, J, Immunofluorescence staining and quantification of DDX4 (*n* = 15 tubules), LIN28A (*n* = 22 tubules) and SYCP3 (*n* = 21 tubules) positive cells per tubule. K, Representative IF staining of GATA4 in adult Ctrl and sKO testis sections and quantification of GATA4⁺ Sertoli cells per seminiferous tubule (*n* = 15 tubules). Data are presented as mean ± SEM.

### SERCA2 is essential for the development of spermatocytes

To pinpoint the onset of spermatogenic defects in SERCA2-sKO mice, we examined multiple time points from P7 to P35, focusing on P10. No apparent defects including testicular development (Fig.3A-C) and its histopathological changes (Fig.3D) and SYCP3^+^ cells were observed in sKO mice at P7 (Fig.3E). However, testicular weight was significantly reduced starting at P12 (Fig.3A-C). Notably, H&E and IF staining revealed diminished darkly stained spermatocytes and fewer SYCP3⁺ cells as early as P10 (Fig.3D, E). To further explore whether the loss of spermatocytes arises from defective early spermatogonia development, we performed IF with spermatogenic markers to characterize the defects in sKO testes. Given that the number of LIN28A⁺ undifferentiated spermatogonia was comparable between sKO and Ctrl mice, whereas c-KIT⁺ and STRA8⁺ cells were markedly reduced from P10 to P14 (Supplementary Fig.4 and Fig. 3F, G), we performed co-IF staining for STRA8 with γH2AX or SYCP3 to distinguish A1 spermatogonia from PL spermatocytes. These two STRA8⁺ populations can be discriminated because A1 spermatogonia lack γH2AX and SYCP3(*24, 25*). The data showed that STRA8^+^SYCP3^-^ and STRA8^+^γH2AX^-^ A1 spermatogonia were preserved but STRA8^+^SYCP3^+^ and STRA8^+^γH2AX^+^ PL spermatocytes were substantially diminished in sKO mice at P10 (Fig. 3H-K). Consistent with the reduction in PL spermatocytes, Ki67⁺ cells were also reduced at P10 (Supplementary Fig. 4E). Consequently, spermatogenic cells exhibited progressive depletion at later developmental stages (Supplementary Fig.4F, G), ultimately leading to male infertility. Collectively, these findings indicate that meiotic initiation and spermatocyte development are severely impaired, while spermatogonia differentiation is resistant to SERCA2 loss during spermatogenesis.

**Fig. 3.**
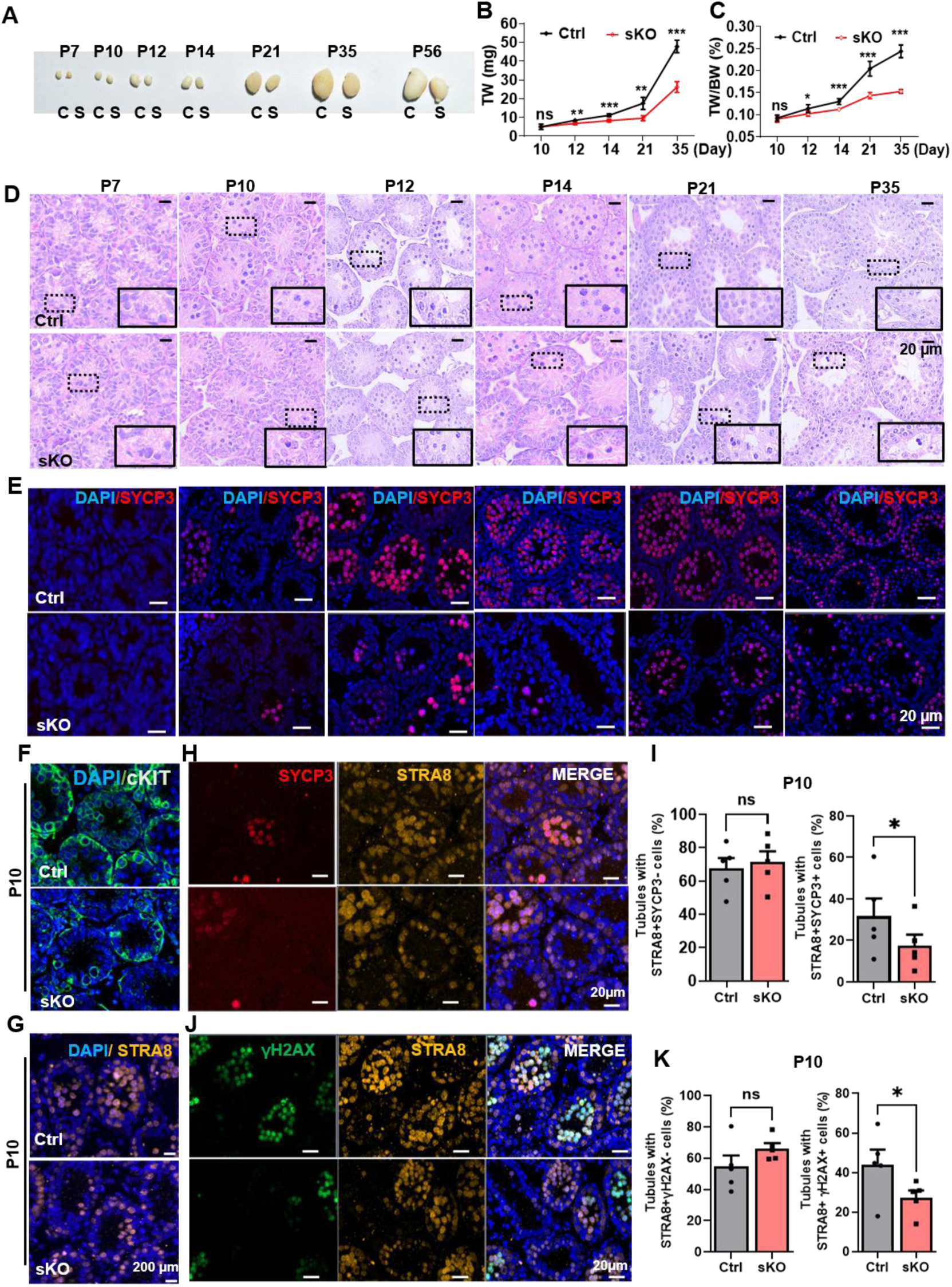
Serca2 deletion delays meiotic initiation. A, Gross morphology of Ctrl and sKO testes at P7, P10, P12, P14, P21, P35 and P56. B, C, Testis weight (TW) and the testis weight-to-body weight ratio (TW/BW) in Ctrl and sKO mice at P10, P12, P14, P21 and P35 (*n =* 5). D, PAS staining of Ctrl and sKO testes at P7, P10, P12, P14, P21 and P35. Boxed regions are enlarged in the insets. E, SYCP3 staining of Ctrl and sKO testes at P7, P10, P12, P14, P21 and P35. F, G, c-KIT and STRA8 staining in P10 testes. H, I, SYCP3/STRA8 co-staining and quantification of tubules containing STRA8⁺SYCP3⁻ or STRA8⁺SYCP3⁺ cells at P10 (n = 5). J, K, γH2AX/STRA8 staining and quantification of tubules containing STRA8⁺γH2AX⁻ or STRA8⁺γH2AX⁺ cells at P10 (n = 5). Data are presented as mean ± SEM.

### SERCA2 is crucial for meiotic DSB repair and crossover formation

Although meiotic initiation was disrupted at P10, a small number of late-stage spermatocytes and haploid spermatids remained detectable in P35 and P90 testes (Fig. 2E). Therefore, we examined whether these mutant germ cells could complete the core meiotic events, including DSB formation and repair, homologous chromosome pairing and synapsis, homologous recombination, and crossover formation. We tracked meiotic progression by analyzing SYCP3 and γH2AX staining in spermatocyte nuclear spreads. In sKO mice, spermatocytes were able to progress through all prophase I substages (PL, L, Z, P, D), yet their stage distribution shifted toward earlier phases: the proportions of PL and L spermatocytes increased, while P and D populations declined relative to Ctrls (Fig. 4A–C), pointing to impaired meiotic prophase progression. We next performed co-IF staining for the synaptonemal complex central element (SYCP1) and axial/lateral element (SYCP3) on chromosome spreads to assess homologous synapsis. Surprisingly, synapsis appeared unperturbed (Fig.4D, E). During meiotic recombination, SPO11-initiated DSBs are resected to ssDNA, coated by RPA, and then replaced by DMC1 for homologous invasion. Mature intermediates are marked by MLH1 foci at crossover sites in pachytene, indicating reciprocal exchange of DNA between homologous non-sister chromatids (*26, 27*). Our further investigation showed that the foci of RPA2 lowered (Fig.4F, G) and MLH1 (Fig.4J, K) foci were reduced, whereas DMC1 foci (Fig.4H, I) were markedly elevated in pachytene cells. Moreover, beyond the XY body, *γ*H2AX signals still persisted along synapsed autosomes in SERCA2 sKO pachytene spermatocytes (Fig.4L, M), indicative of persistent DNA damage or defective repair. Overall, these results suggest that SERCA2 is vital for meiotic DSB repair and crossover formation.

**Fig. 4.**
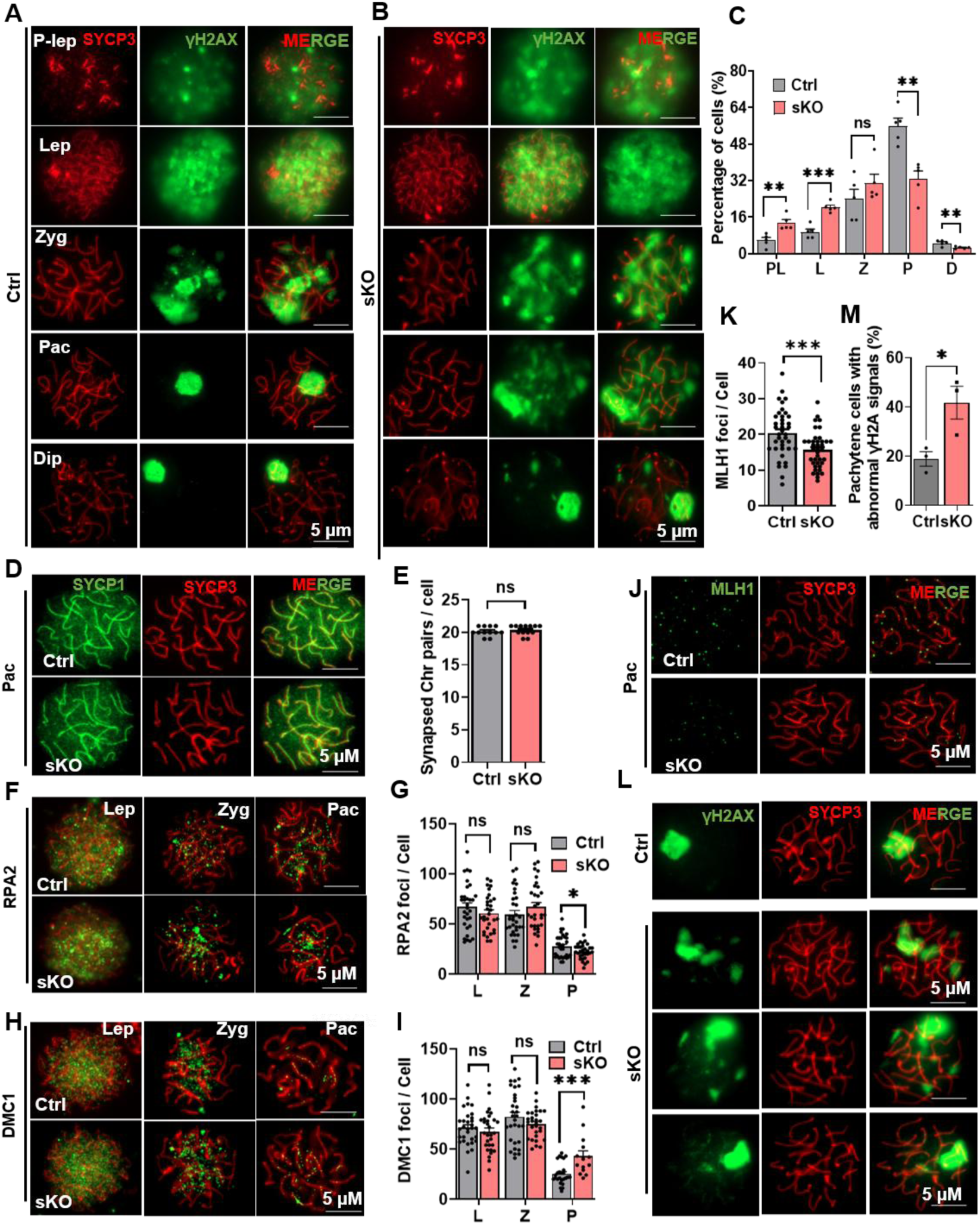
Serca2 deletion disrupts meiotic prophase I progression, recombination and crossover formation. A, B, SYCP3/γH2AX staining of chromosome spreads from Ctrl (A) and sKO (B) spermatocyte. C, Quantification of spermatocytes at each meiotic prophase I stage (*n =* 6). D, E, SYCP1/SYCP3 staining of pachytene spermatocytes and quantification of synapsed chromosome pairs from Ctrl (*n* = 12 cells) and sKO (*n* = 13 cells) spermatocyte. F, G, RPA2/SYCP3 staining and quantification of RPA2 foci per spermatocyte at the leptotene (L), zygotene (Z) and pachytene (P) stages in Ctrl and sKO mice (n = 32 cells). H, I, DMC1/SYCP3 staining and quantification of DMC1 foci per spermatocyte at the indicated meiotic stages (Ctrl: L and Z, n = 31 cells each; P, n = 26 cells; sKO: L and Z, n = 30 cells each; P, n = 14 cells). J, K, MLH1/SYCP3 staining and quantification of MLH1 foci per pachytene spermatocyte (*n* = 39 cells). L, M, γH2AX/SYCP3 staining and percentage of pachytene spermatocytes with abnormal γH2AX signals (*n* = 3). Data are presented as mean ± SEM.

### SERCA2 deletion drives stage-dependent transcriptomic shifts: from unfolded protein response (UPR) disturbance to iron metabolism and meiotic defects

To dissect the molecular mechanisms by which SERCA2 regulates meiosis, we performed transcriptomic analysis on purified c-KIT^+^ germ cells (Fig.5A-I), the P12 (Fig.5J-L) and P14 testes (Fig.5M-Q), respectively. The c-Kit^+^ cells showed substantially altered transcriptome profiles, in which most genes changed modestly (Supplementary Table 1), whereas the most prominent transcriptional shifts were enriched in cellular stress-response pathways in sKO mice. GSEA analysis (Supplementary Table 2) revealed robust activation of the ER-associated UPR, accompanied by enhanced protein processing and turnover, and lipid biosynthesis (Fig.5C, D). By contrast, the ribosomal protein-synthesis machinery was suppressed, with ATP production, oxidative phosphorylation, nucleoside metabolism and cellular respiration reduced (Fig.5E-G). Analysis of differentially expressed genes (Fig. 5H) and qPCR validation of UPR markers including *Atf4, Ddit3* and *Xbp1* (Fig. 5I) in c-KIT⁺ cells further supported these findings. Thus, early SERCA2 loss triggers an adaptive UPR in this cell population. In P12 testes, iron turnover (iron ion binding) was significantly upregulated, together with marked activation of lipid biosynthetic programs such as sterol and cholesterol biosynthesis (Fig.5J). Membrane-disruption pathways were also induced (Fig. 5J), while pathways related to chromosome structure, including CENP-A-containing chromatin, were suppressed, indicating plasma membrane and chromosomal damage (Fig. 5K and Supplementary Table 3). Together with the top differentially altered genes (Fig. 5L and Supplementary Table 4) these observations suggest that ferroptosis is activated evidently in spermatocytes, partially explaining the disrupted lipid metabolism and chromosomal abnormalities arising from SERCA2 deletion. At P14, testes showed activation of the phospholipase D signaling pathway (Fig. 5M), further ferroptosis driving (Fig. 5N), alongside suppression of multiple meiotic events including homologous recombination (Fig. 5O and Supplementary Fig.5A and Table 5). This meiotic suppression was evidenced by downregulation of numerous meiosis-associated genes such as *Meiob*, *Stra8*, *Sycp1*, *Sycp3*, and *Rap2* (Fig. 5P and Supplementary Table 6). Notably, spermiogenesis-related genes, which should normally be repressed at this stage, were aberrantly upregulated (Fig. 5Q and Supplementary Fig.5B). In aggregate, transcriptomic profiling reveals that SERCA2 ablation drives progressive spermatocyte dysfunction: an initial adaptive stress response, subsequent widespread transcriptional dysregulation, notably in iron metabolism, and eventual breakdown of meiotic function (Fig. 5R).

**Fig. 5.**
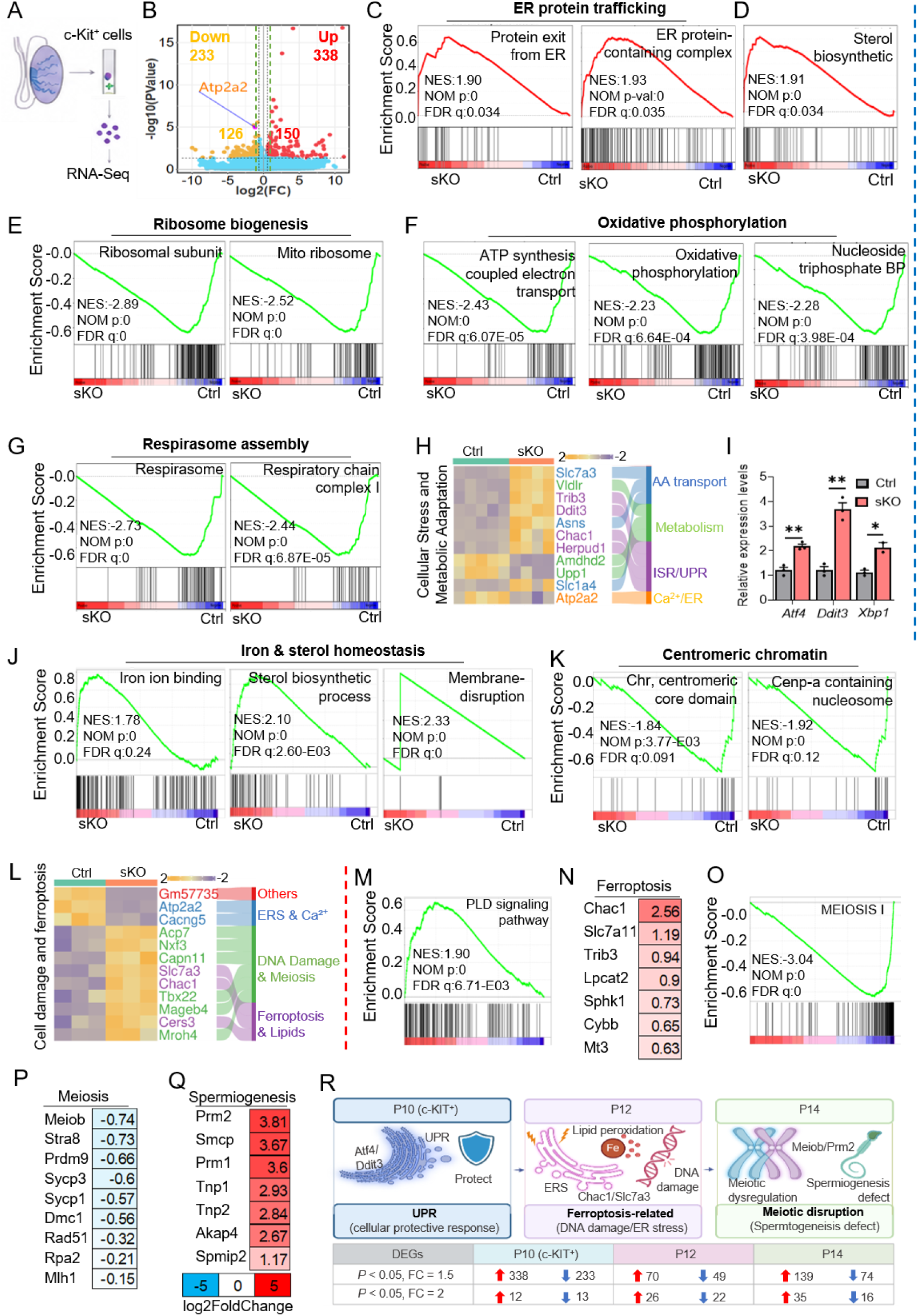
Time course transcriptomic changes in SERCA2 sKO mice. A, Schematic of c-KIT⁺ germ cell isolation from P10 Ctrl and sKO testes for RNA sequencing. B, Volcano plot showing gene expression changes in P10 sKO c-KIT⁺ cells relative to Ctrl cells. At *P* value < 0.05, 338 genes were upregulated and 233 were downregulated using a 1.5-fold change cutoff, whereas 150 genes were upregulated and 126 were downregulated using a 2-fold change cutoff. Atp2a2 is indicated. C–G, Gene set enrichment analysis (GSEA) of P10 c-KIT⁺ cell transcriptomes showing enrichment profiles for protein export from ER and ER protein-containing complexes (C), sterol biosynthesis (D), ribosomal subunits and mitochondrial ribosomes (E), ATP synthesis-coupled electron transport, oxidative phosphorylation and nucleoside triphosphate biosynthesis (F), and the respirasome and respiratory chain complex I (G). H, Heatmap showing the expression of selected genes associated. Functional annotations are shown on the right. I, RT–qPCR validation of Atf4, Ddit3 and Xbp1 mRNA expression in c-KIT⁺ cells isolated from P10 Ctrl and sKO testes. J, K, GSEA of P12 whole-testis transcriptomes showing selected gene sets positively (J) or negatively (K) enriched in sKO testes relative to Ctrl testes. L, Heatmap showing the expression of selected genes associated with ER stress and Ca²⁺ regulation, DNA damage and meiosis, and ferroptosis and lipid metabolism in P12 Ctrl and sKO testes. M, GSEA enrichment plot of the phospholipase D signalling pathway from P14 whole-testis transcriptome. N, Heatmap showing log2FoldChange of selected ferroptosis-associated genes. O, GSEA enrichment plot of the meiosis I pathway. P, Q, Heatmaps showing log2FoldChange values for selected genes associated with meiosis (P) and spermiogenesis (Q) in P14 sKO testes relative to Ctrl testes. R, Schematic summary of transcriptional changes in P10 c-KIT⁺ cells and P12 and P14 whole testes, with the numbers of upregulated and downregulated genes at the indicated thresholds. For GSEA, positive and negative normalized enrichment scores indicate enrichment in sKO and Ctrl samples, respectively. Normalized enrichment scores (NES), nominal *P* values and false discovery rate (FDR) q values are shown in the plots. ER, endoplasmic reticulum; ISR, integrated stress response; UPR, unfolded protein response; DEGs, differentially expressed genes; FC, fold change.

### SERCA2 is required for the homeostasis of Fe²⁺ storage and protein phosphorylation regulation in meiosis

We next asked whether these transcriptomic alterations were propagated to the protein levels, where physiological functions are ultimately executed, thereby further dissecting the mechanism of SERCA2-mediated regulation of meiosis. Considering the prominent phenotypic and transcriptomic defects in P12 testes, we chose this stage for proteomic and phosphoproteomic profiling, which did uncover abundant alterations in protein abundance and phosphorylation (Fig. 6A, Supplementary Table 7,8). Functional enrichment based on GO analysis and the functions of top differential proteins showed that they were predominantly involved in biological processes including protein lipidation, ion activity, lipid metabolism, and meiotic chromosome segregation (Fig. 6B-D). KEGG analysis corroborated these findings, further suggesting the activation of ferritinophagy (Fig. 6E), a ferroptosis-associated pathway for ferritin degradation via FTH1-NCOA4 interaction (*28*), which may underlie these perturbed biological processes. Concordantly, phospho-proteomic analysis showed that proteins with altered phosphorylation were predominantly involved in meiosis I events (Fig. 6F), ER stress, Ca^2+^ imbalance, ferroptosis linked to ion and antioxidant homeostasis (Fig. 6G) in sKO testes. We next systematically screened proteins and phosphosites from our proteomic and phosphoproteomic datasets across the six core steps of iron metabolism: uptake, trafficking, storage, mobilization, utilization, and export (Fig.6H). Only proteins governing iron storage and mobilization were altered; specifically, FTH1 and NCOA4 abundance decreased, while NCOA4 phosphorylation at the S505 site increased (Fig.6D, G). Further analyses suggested ferroptosis was mainly regulated by FTH1 and GPX4 down regulation at the protein level (Fig.6I).

**Fig. 6.**
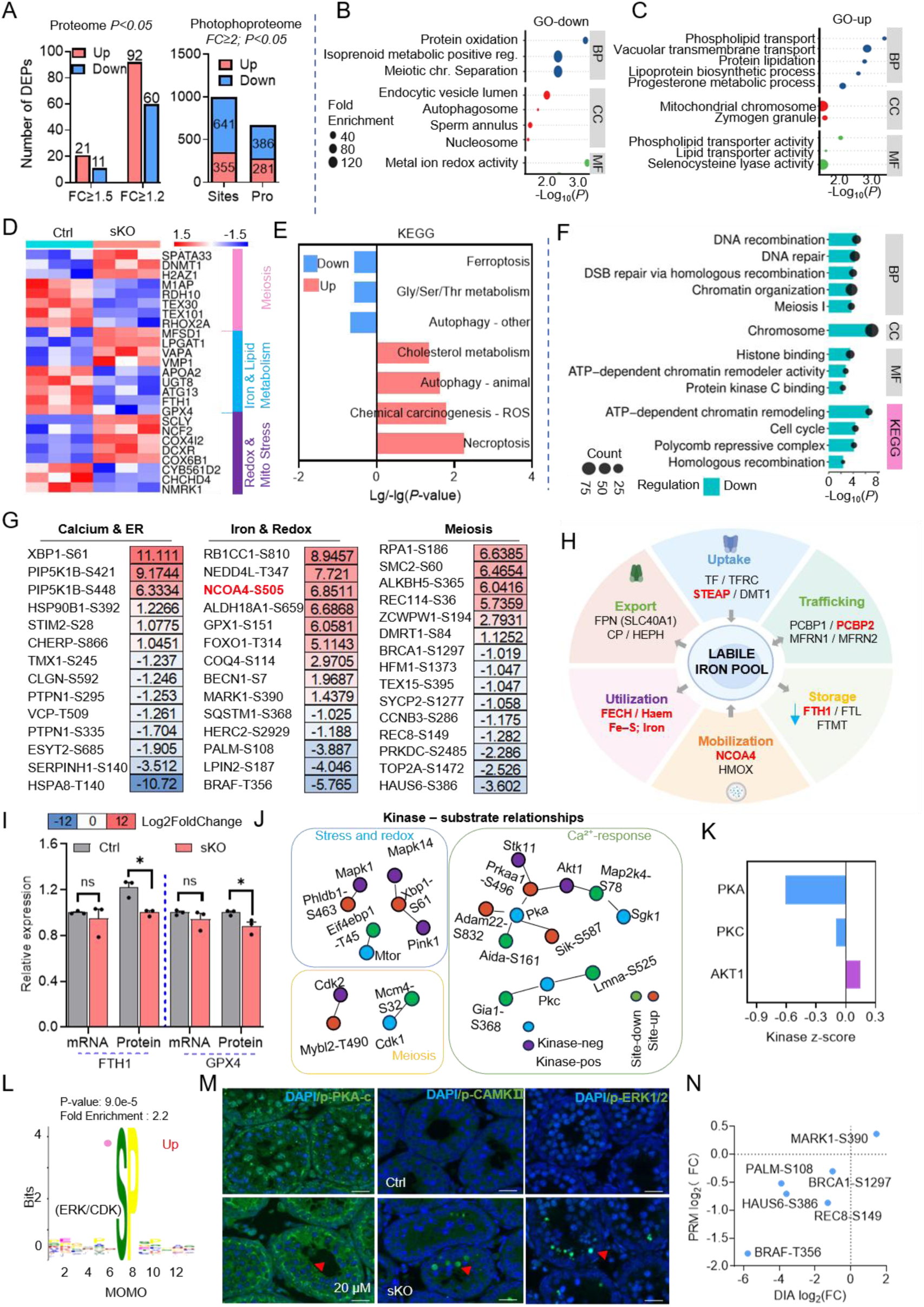
Proteomic and phosphoproteomic analyses reveal altered meiotic and ferroptosis-related molecular profiles in SERCA2-deficient testes. A, Numbers of differential proteins, differentially phosphorylated sites and their corresponding proteins in P12 sKO testes relative to Ctrl testes. B, C, GO terms enriched among downregulated (B) and upregulated (C) proteins. D, Heatmap showing the abundance of selected proteins associated with meiosis, autophagy and iron metabolism, and redox and mitochondrial stress in Ctrl and sKO testes. E, Kyoto Encyclopedia of Genes and Genomes (KEGG) pathways enriched among downregulated and upregulated proteins. F, GO terms and KEGG pathways enriched among proteins with downregulated phosphorylation sites. Dot sizes indicate the numbers of proteins assigned to each term. G, Differentially phosphorylated sites in proteins associated with meiosis, iron metabolism and redox regulation, and Ca²⁺ regulation and the ER. Protein names and phosphorylation sites are indicated. H, Schematic overview of iron metabolism and the major proteins involved in iron uptake, intracellular trafficking, storage, mobilization, utilization and export. Proteins detected in the proteomic dataset are highlighted in red. I, Relative mRNA and protein abundance of FTH1 and GPX4 in Ctrl and sKO testes, derived from P12 transcriptomic and proteomic datasets, respectively. J, Kinase–substrate relationships network associated with stress and redox regulation, meiosis and Ca²⁺ responses. K, Kinase z-scores for PKA, PKC and AKT1. L, Sequence logo of selected motifs enriched around upregulated phosphorylation sites. M, Representative immunofluorescence images of phosphorylated PKA-c and CaMKII and ERK1/2 in P21 Ctrl and sKO testis sections. N, Comparison of log₂(FC) values for selected phosphorylation sites between DIA-based phosphoproteomics and PRM-based targeted phosphoproteomics.

Since the phosphorylation status is governed by upstream kinase activity, we employed Kinase–Substrate Enrichment Analysis (KSEA) and Modification Motifs Tools (https://meme-suite.org/meme/) to identify protein kinases responsive to Ca^2+^ homeostasis regulation, as inferred from the phosphorylation status of their substrates (Fig. 6J,K and Supplementary Table 9) and the characteristics of peptide sequences with significant differences in phosphorylation modification levels (Fig. 6L), respectively. The results revealed suppression of multiple Ca²⁺-dependent kinases including PRKACA (PKA) and PRKCA (PKC), alongside activation of AKT1 and ERK1/2 (Fig. 6K, L). IF staining further confirmed that, in spermatocytes after SERCA2 sKO, PKA was inhibited, whereas CAMKII and ERK1/2 were activated via phosphorylation (Fig. 6M). We then applied parallel reaction monitoring (PRM) to validate the high-confidence differentially phosphorylated sites, confirming one upregulated and five downregulated sites (Supplementary Table 10). In sKO cells, decreased phosphorylation was observed at PALM S108, BRAF T356, REC8 S149, and BRCA1 S1297 (Fig. 6N). The corresponding proteins are known to function in plasma-membrane morphology (*29*), cell division/survival (*30*), and meiosis (*31, 32*), respectively. These protein specific phosphorylation sites may be particularly responsive to SERCA2 loss or disrupted Ca²⁺ homeostasis to coordinate meiotic programs. Overall, these results demonstrate that SERCA2 might play crucial roles in governing iron metabolism and maintaining phosphoregulatory balance during meiosis.

### SERCA2 regulates spermatocytes fate via the NCOA4–FTH1 iron metabolism and NRF2-GPX4 antioxidation

Considering that the foregoing multi-omics evidence suggests ferroptosis induced by ER-stress-related Fe²⁺ metabolic disturbance and oxidative stress perturbation may be the principal cause of spermatocyte developmental defects, we next investigated markers linked to ER stress and ferroptosis to assess its contribution and dissect the underlying molecular mechanism. The data revealed sustained upregulation of the ER stress markers GRP78 and DDIT3 (Fig.7A and Supplementary Fig.7A). Ultrastructural analysis also revealed swollen, vacuolated ER, aberrant mitochondrial morphology, and accumulated autophagosomes in numerous pachytene spermatocytes from SERCA2 sKO mice (Fig.7B). To investigate whether Ca^2+^ and Fe^2+^ homeostasis are interconnected, we examined the abundance and subcellular distribution of both ions using fluorescent probes. SERCA2 deletion induced regional divergence in the cytoplasmic distribution and levels of Ca²⁺ and Fe²⁺ in spermatocytes, accompanied by altered co-localization (Fig.7C, D and Supplementary Fig.7C-E) detected by chemical and genetically encoded Ca²⁺ reporters as well as Fe²⁺ indicators. The overall cytoplasmic Ca²⁺/Fe²⁺ ratio was markedly elevated (Fig. 7G). By contrast, co-staining with the ER-targeted low-affinity Ca²⁺ probe Fluo-5N and the Fe²⁺ probe FerroOrange showed Fe²⁺ accumulation in Ca²⁺-enriched ER regions (Fig. 7E, F), alongside a lowered ER Ca²⁺/Fe²⁺ ratio (Fig. 7H). These findings further indicated specific link between SERCA2-mediated Ca^2+^ balance and Fe^2+^ turnover. We then systematically characterized ferroptosis in sKO spermatocytes. Decreased glutathione (GSH) content (Fig.7I) and increased free Fe²⁺ (Fig.7J, K; Supplementary Fig.7F) triggered reactive oxygen species (ROS) accumulation (Fig.7L, M; Supplementary Fig.7G), lipid peroxidation (LPO) (Fig.7 N, O; Supplementary Fig.7H), and reduced levels of the antioxidant superoxide dismutase (SOD) (Fig.7P). Consistently, increased malondialdehyde (MDA), an end product of lipid peroxidation (Fig.7Q), and mitochondrial membrane potential (MMP) collapse (Fig.7R, S; Supplementary Fig.7I) substantiated the onset of oxidative stress- and Fe^2+^-dependent ferroptosis in spermatocytes.

**Fig. 7.**
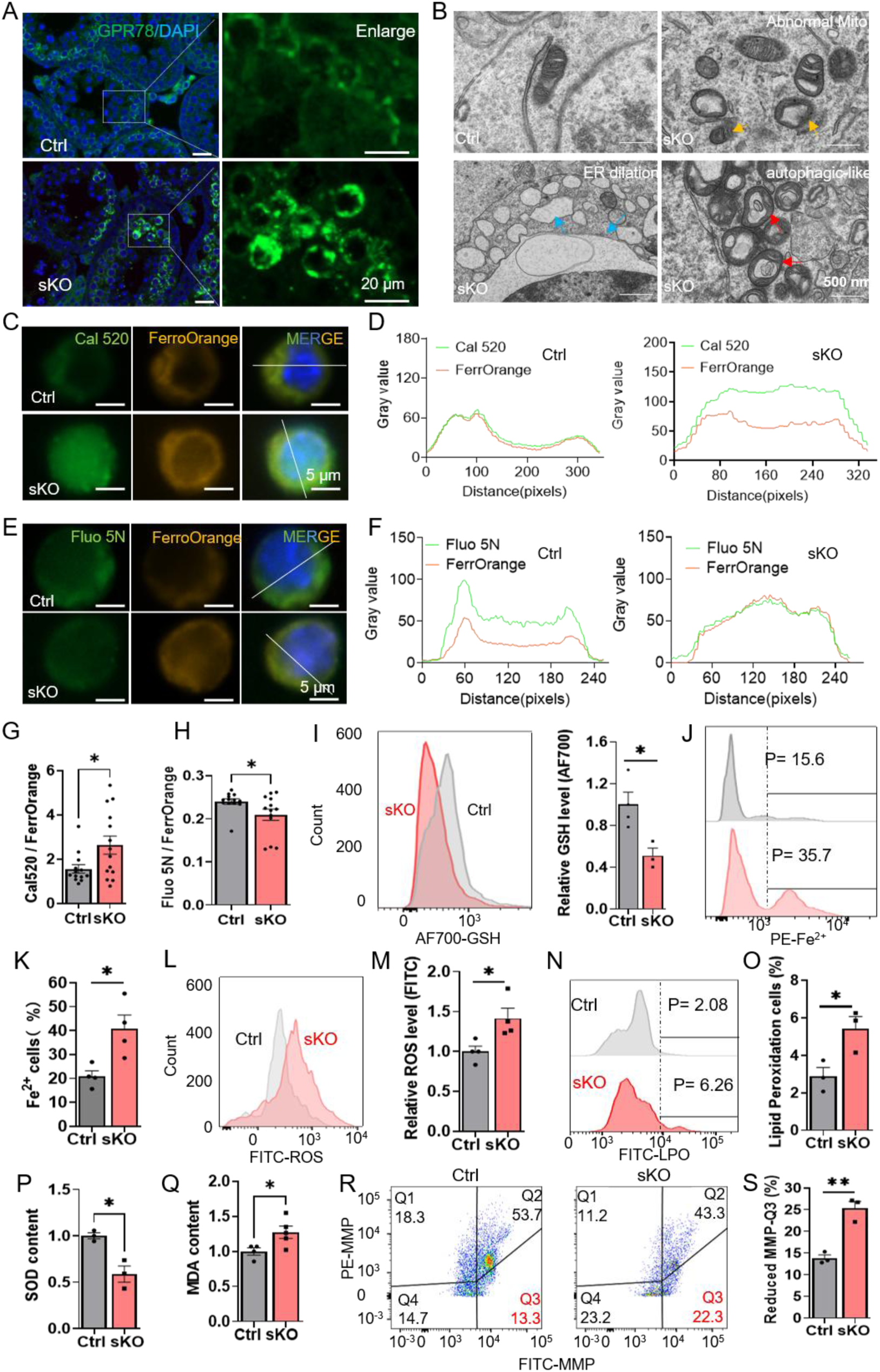
Disruption of Ca²⁺–Fe²⁺ ion balance and initiation of ferroptosis in SERCA2-deficient spermatocytes. A, GRP78 immunofluorescence staining in Ctrl and sKO testis sections. B, Transmission electron microscopy of Ctrl and sKO spermatocytes. Yellow, blue and red arrowheads indicate abnormal mitochondria, ER dilation and autophagic-like, respectively. C–F, Representative fluorescence images of Ctrl and sKO spermatocytes co-stained with Calbryte 520 and FerroOrange (C) or Fluo-5N and FerroOrange (E), with corresponding fluorescence intensity profiles along the white lines (D, F). G, H, Quantification of Calbryte 520/FerroOrange (Ctrl, n = 13 cells; sKO, n = 14 cells)) and Fluo-5N/FerroOrange (n = 13 cells) fluorescence intensity ratios. I–K, Representative flow cytometry histograms and quantification of intracellular GSH (n=3) and Fe²⁺ (n=4) in Ctrl and sKO testicular cells. L, M, Representative flow cytometry histograms and quantification of ROS in Ctrl and sKO testicular cells (n=4). N, O, Representative flow cytometry histograms and quantification of intracellular LPO (n=3). P, Q, Relative superoxide dismutase (SOD) and malondialdehyde (MDA) contents in Ctrl and sKO testes (P, n = 3; Q, Ctrl, n = 4; sKO, n = 5). R, S, Representative flow cytometry profiles and quantification of cells with reduced mitochondrial membrane potential (n=3). Data are presented as mean ± SEM.

Defects in any of the steps of iron metabolism can trigger ferroptosis. Our multi-omics data suggested that ferroptosis in sKO spermatocytes was primarily driven by ferritinophagy (Fig.5-6). We therefore first assessed autophagic activity by detecting LC3 puncta. In sKO spermatocytes, the number of LC3 foci significantly was elevated (Fig.8A). Moreover, the core proteins of ferroptosis resistance, NRF2, FTH1, NCOA4 and GPX4, were robustly downregulated (Fig.8B-D). This indicated that ferroptosis of spermatocytes might result from the activation of the NCOA4-FTH1 Fe^2+^ release axis and the inactivation of the NRF2-GPX4 resistance axis. The subsequent evidence precisely supported our hypothesis. In sKO spermatocytes, the interaction of NCOA4 with FTH1 was enhanced as indicated by Co-IF, Co-IP and proximity ligation assay (PLA) (Fig.8E-I). Concurrently, although NRF2 translocated into the nucleus (Fig. 8J, K), it failed to induce transcriptional upregulation of *Gpx4* and *Fth1* at their promoters (Fig.8L, M). Overall, these data support the notion that SERCA2 is of great significance for the Fe^2+^ storage and antioxidant defense of spermatogenic cells.

**Fig. 8.**
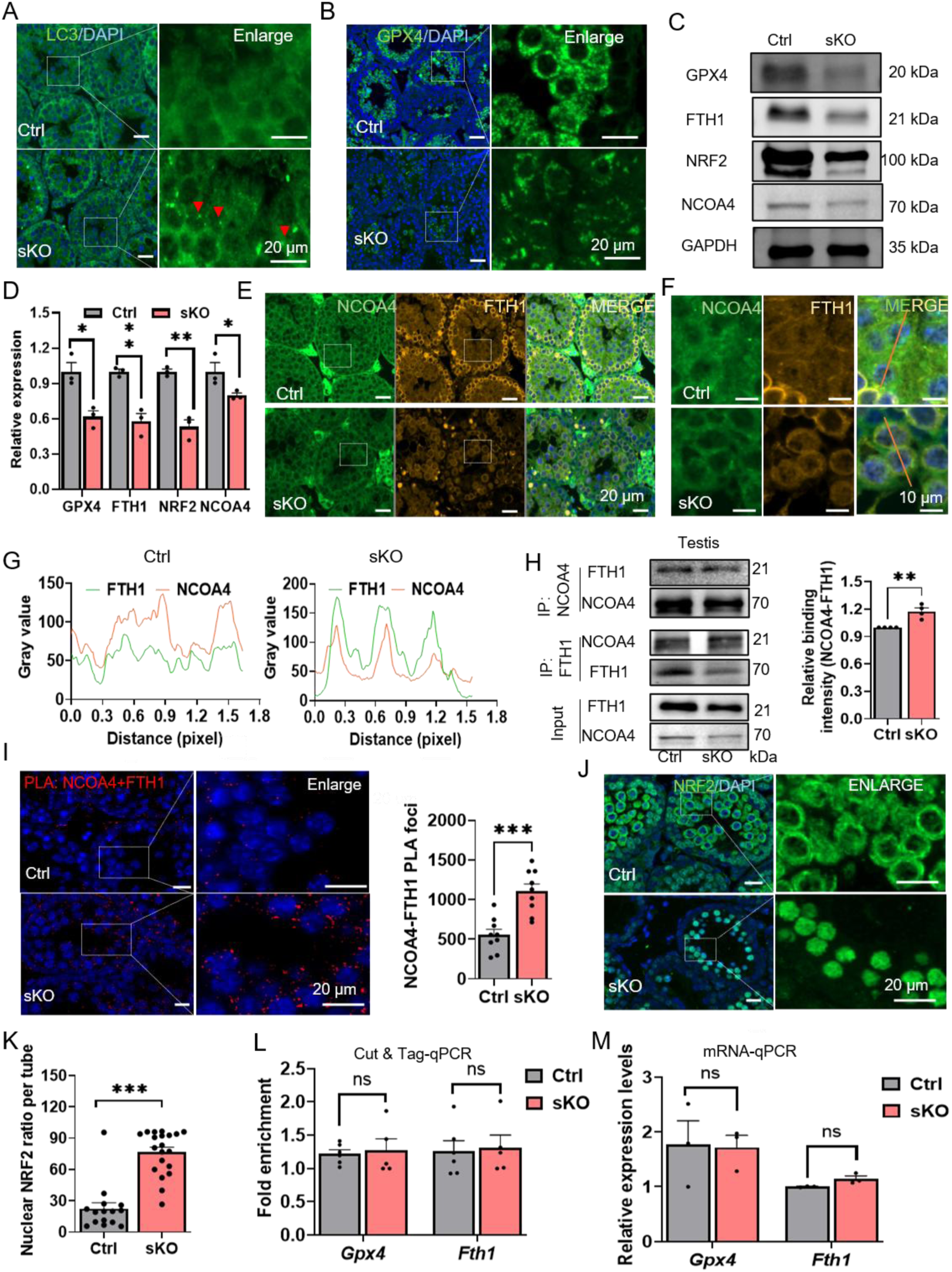
Dysfunction of the NCOA4–FTH1 and NRF2–GPX4 pathways contribute to spermatocyte death upon SERCA2 ablation. A, B, Immunofluorescence staining of LC3 (A) and GPX4 (B) in Ctrl and sKO testis sections. Red arrowheads indicate LC3 puncta. C, D, Western blot analysis (C) and quantification (D) of GPX4, FTH1, NRF2 and NCOA4 in Ctrl and sKO testes. GAPDH was used as a loading control (n = 3). E–G, NCOA4 and FTH1 immunofluorescence staining (E, F) and fluorescence intensity profiles along the indicated lines (G) in Ctrl and sKO testis sections. Boxed regions (E) are shown at higher magnification on the right (F). H, Co-immunoprecipitation of NCOA4 and FTH1 in Ctrl and sKO testes and quantification of the NCOA4–FTH1 interaction (n = 4). I, Proximity ligation assay (PLA) for the NCOA4–FTH1 interaction in Ctrl and sKO testis sections (n = 9). J, K, Representative NRF2 immunofluorescence images and quantification of the spermatocytes with nuclear NRF2 localization in Ctrl and sKO testes (Ctrl, n = 15 cells; sKO, n = 20 cells). L, NRF2 enrichment at the Gpx4 and Fth1 promoter regions in sorted Ctrl and sKO spermatocytes, assessed by CUT & Tag–qPCR (Ctrl, n = 6; sKO, n = 5). M, Relative Gpx4 and Fth1 mRNA levels in sorted Ctrl and sKO spermatocytes, measured by RT-qPCR (n=3). Data are presented as mean ± SEM.

### Inhibition of ferroptosis rescues the developmental defects in SERCA2-deleted spermatocytes

Given that ferroptotic cell death likely drives spermatocyte loss and subsequent azoospermia, we treated mice with Fer-1, a well-characterized selective ferroptosis inhibitor that functions as a lipophilic radical-trapping antioxidant and terminates lipid peroxidation chain reactions by scavenging lipid peroxyl radicals (*33*), to examine whether ferroptosis blockade could rescue spermatocyte defects. IF staining (Fig. 9A–D) and WB (Fig. 9E, F) analyses demonstrated that Fer-1 indirectly inhibited ferroptosis through the restoration of FTH1 and GPX4 expression, the efficacy of ferroptosis inhibition in rescuing the defective spermatocyte development elicited by SERCA2 deletion. In contrast to the SERCA2 sKO groups, Fer-1 intervention alleviated excessive Ca²⁺ overload in spermatocytes (Fig. 9G), elevated testis weight (Fig. 9H), and restored spermatogenic cell development at P21 (Fig.9I). Quantitative analysis of germ-cell markers DDX4 (Fig.9J, L) and SYCP3 (Fig.9K, L) further confirmed that the inhibition of ferroptosis could dramatically recovered spermatocyte counts in sKO testes. These findings establish that disrupted iron homeostasis contributes to meiotic failure.

**Fig. 9.**
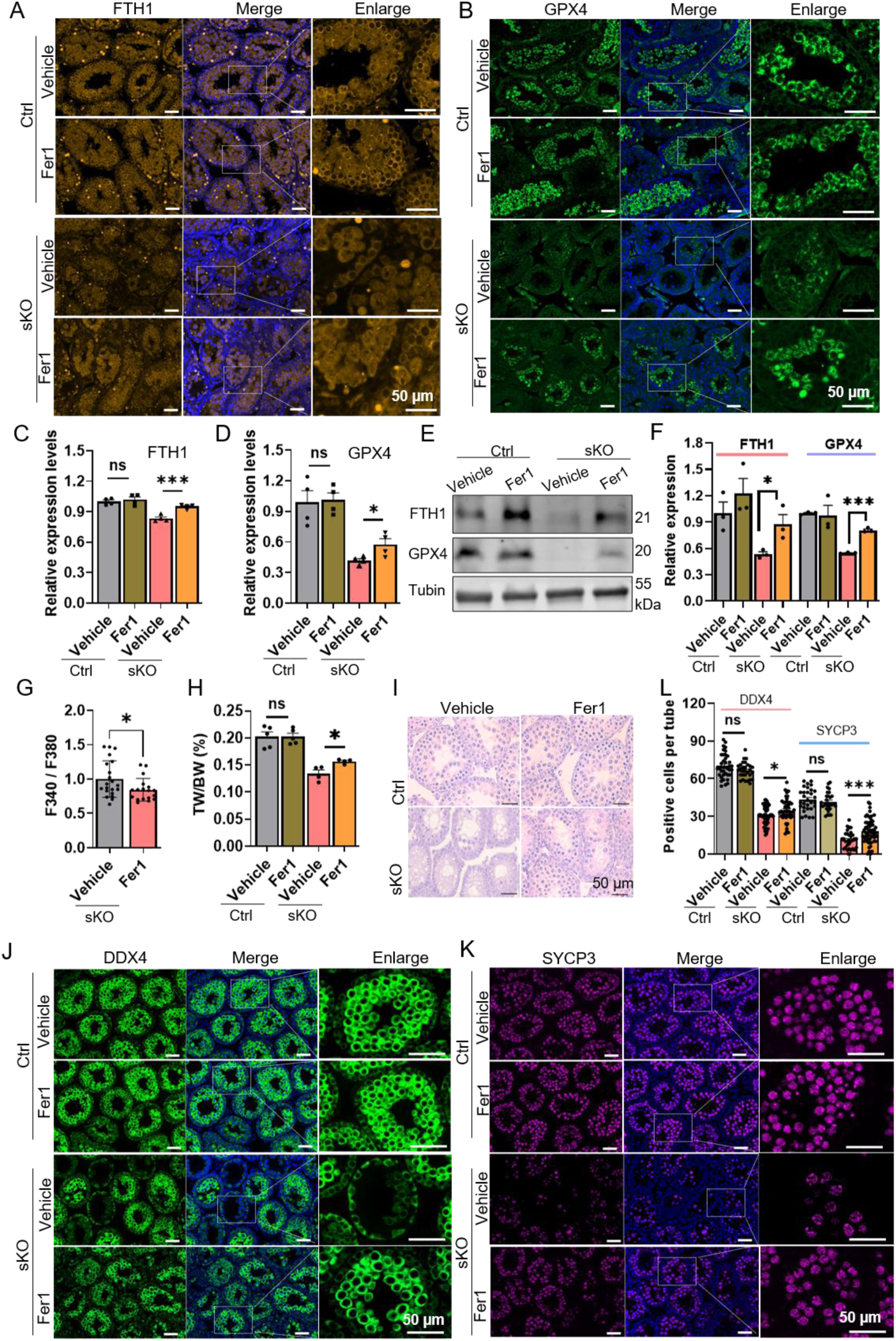
Ferrostatin-1 partially rescues spermatogenic defects in Serca2-deficient mice. A–D, Immunofluorescence staining and quantification of FTH1 (A, C) and GPX4 (B, D) in testis sections from vehicle- or ferrostatin-1-treated Ctrl and sKO mice (n=4). E, F, Western blot analysis (E) and quantification (F) of FTH1 and GPX4 in testes from the indicated groups (n=3). Tubulin was used as a loading control. G, The rescue effect of Fer-1 on elevated Ca²⁺ overload (Ctrl, n=21, sKO, n=18). H, TW/BW ratios of vehicle- or ferrostatin-1-treated Ctrl (n=5) and sKO (n=4) mice. I, PAS histological analysis of testes from the indicated groups. J-L DDX4 and SYCP3 immunofluorescence staining and quantification of DDX4 or SYCP3-positive cells per seminiferous tubule (L). Data are presented as mean ± SEM.

## Discussion

Global KO of key Ca²⁺ homeostasis regulators such as *Piezo1*, *Serca2* and *Itpr1* results in embryonic lethality or postnatal mortality before adulthood (*34–36*), yet many other Ca²⁺ regulators are dispensable for male fertility (*37–40*), leaving the roles of Ca²⁺ signaling/homeostasis in spermatogenesis poorly understood. We demonstrate that SERCA2 deletion triggers coupled Ca^2+^ and Fe^2+^ dyshomeostasis and subsequent azoospermic infertility. SERCA2 loss disrupts DSB repair and crossover formation, and drives progressive spermatocyte dysfunction. Mechanistically, the NCOA4–FTH1 and NRF2–GPX4 axes function in concert to sustain normal meiosis. These findings uncover an unrecognized ER Ca²⁺/iron–ferroptosis axis that acts as a non-nuclear regulatory module for mammalian meiosis.

The prevailing model states that SERCA2 loss induces cytotoxicity through rapid cytosolic Ca²⁺ overload and sustained ER stress (*23, 41*). However, our data contradict this simple paradigm: sKO c-Kit⁺ spermatogonia and PL to mid-P spermatocytes maintain close-to-baseline cytosolic Ca²⁺, with substantial Ca²⁺ overload restricted to P21 pachytene spermatocytes. This observation implies that spermatocytes rely on intrinsic Ca²⁺ buffering to compensate for impaired ER Ca²⁺ recycling in early meiosis. Whether other Ca^2+^ toolkits, such as PMCA, NCX or other SERCA isoforms, mediate this compensation remains to be determined (*4*). The buffering capacity is progressively exhausted as meiosis advances, driving cytosolic and mitochondrial Ca²⁺ buildup. Consistently, Tg stimulation confirmed diminished ER Ca²⁺ stores and enhanced SOCE in sKO spermatocytes; exaggerated SOCE further aggravated cytosolic Ca²⁺ burden, matching the known role of SERCA2 in SOCE regulation across other cell types (*42, 43*). Beyond homeostatic Ca²⁺ handling, SERCA2 is critical for shaping stimulus-coupled Ca²⁺ signals that govern cellular physiology (*44, 45*), implying a conserved mechanism may operate in spermatocytes. We found that retinoic acid (RA), a core meiotic regulator (*46*), robustly elevated Ca²⁺ transients in a subset of spermatocytes, and this response was amplified in sKO cells (Supplementary Fig.2G-I), likely due to impaired ER Ca²⁺ sequestration. While RA classically signals via nuclear transcriptional programs (*47*), rapid non-genomic RA-evoked Ca²⁺ mobilization, potentially mediated by Gαq–PLC–IP₃R-dependent ER Ca²⁺ release (*48, 49*), has been documented in other cell types (*50*). We therefore proposed that this pathway may mediate RA-triggered Ca²⁺ responses in spermatocytes.

Ca²⁺ modulates diverse kinases and phosphatases (*51*), driving gene transcription via CaM/CaMKII-CREB, CaM/CaN-NFATCs/TFEB modules or other Ca^2+^-dependent transcription factors (*4*). Our data revealed PKA suppression coupled with ERK1/2 and CaMKII activation in sKO spermatocytes. Despite elevated CaMKII phosphorylation in some spermatocytes, CaM, CaN (Supplementary Fig.6A-C), and the tested Ca²⁺-sensitive transcription factors showed no change (Supplementary Fig.6D-G). This suggests that SERCA2-dependent Ca²⁺ signaling may act via a distinct phosphorylation regulatory network or uncharacterized transcription factors in spermatocytes (Supplementary Fig.6H). Known meiotic PKA substrates have been predominantly characterized in oocytes (*52*). PKA activates WEE1B and sequesters Cdc25C at S287 via 14-3-3, jointly maintaining CDK1 in an inactive state(*53*). In the present study, aberrant PKA/ERK signaling in sKO mice indicated its meiotic function, supported by GO enrichment of kinase substrates associated with chromosome remodeling and meiotic cell-cycle progression (Supplementary Fig. 6I–J). SERCA2 depletion decreased phosphorylation of core meiotic proteins REC8 and BRCA1. Whether analogous Ca²⁺–PKA/ERK signaling operates in spermatocytes remains unproven, requiring further biochemical assays to map kinase–substrate relationships and establish the meiotic specificity of this phosphoregulation.

Regarding the impact of SERCA2 deletion on spermatogenesis, the first major detectable phenotype appears at P10, the onset of meiotic initiation. Nevertheless, a fraction of germ cells can still enter and complete meiosis. However, late-stage germ cells undergo massive death, and the few haploid spermatids that do develop are largely morphologically abnormal, culminating in azoospermia. Consistent with earlier reports in other cell systems (*54*), SERCA2 serves as a critical cell-fate regulator. Distinct from TMEM203 and ORAI1, established Ca²⁺ homeostasis factors that mainly govern post-meiotic spermiogenesis, ER-resident SERCA2 is required for normal progression of meiotic prophase I (*17, 18*). Strikingly, SERCA2 deficiency preserves synapsis but causes persistent pachytene γH2AX, increased DMC1, decreased RPA2 and MLH1 foci. Normal synapsis suggests that homologous pairing and synaptonemal-complex (SC) assembly are unlikely to constitute the primary lesion (*55*). The retention of γH2AX on synapsed autosomes reflects stalled DSB repair after strand invasion, limiting crossover maturation (*56, 57*). Unlike mutants of core meiotic factors such as *Mlh1*- or *Dmc1-null* spermatocytes (*58, 59*), *Serca2* sKO spermatocytes form intact SCs, ruling out synapsis failure. Unrepaired DSB and reduced crossovers instead arise secondarily from oxidative damage triggered by perturbed Ca²⁺-Fe²⁺ homeostasis, revealing a cytoplasmic layer controlling meiotic recombination. Meiotic progression is controlled by many core factors including REC8 (*60*) and BRCA1 (*31*), whose functions depend on dynamic phosphorylation (*61–64*). Intriguingly, sKO germ cells show diminished REC8 S149 and BRCA1 S1297 phosphorylation, and these residues are distinct from known sites (*61, 63, 65*), suggesting they are novel phosphosites acting as Ca²⁺-responsive regulators. Thus, we propose that perturbed Ca²⁺ homeostasis compromises meiotic progression directly via oxidative stress-and iron-mediated membrane and DNA damage, alongside indirectly remodeling of Ca²⁺-dependent kinase and post-translational modification of meiotic regulators.

To sustain survival, SERCA2-deficient c-KIT⁺ spermatogonia and spermatocytes initially activate the UPR, suppressing translational machinery and reducing metabolic demand and ATP production. Sustained damage subsequently drives irreversible oxidative, iron-dependent damage and meiotic arrest. Although apoptosis can be detected in SERCA2-deficient spermatocytes, TUNEL positivity and apoptotic signaling are not dominant. We therefore focused on the contribution of ferroptosis, guided by our omics data. Validation of ferroptosis markers (GSH, SOD, ROS, LPO, MDA, Fe²⁺, MMP (*66*)) support our hypothesis that ferroptosis acts as a key mediator of meiotic failure. Previous studies have demonstrated robust crosstalk between Ca²⁺ and Fe²⁺ signaling. Ca²⁺ channels regulate iron homeostasis, while iron metabolism reciprocally alters Ca^2+^ signaling; with mitochondrial dysfunction and oxidative stress acting as established intermediates that reinforce this ionic imbalance. (*67–69*). Our simultaneous Ca²⁺/Fe²⁺ imaging shows coordinated homeostasis and differential subcellular localization of the two ions. SERCA2 deletion disrupts this balance, distorting the ER Ca²⁺/Fe²⁺ ratio and impairing ER function. These findings support that SERCA2-dependent Ca²⁺ homeostasis controls iron turnover in spermatocytes.

Recent studies first established a link between SERCA2-dependent Ca²⁺ signaling and ferroptosis via the SERCA2–VDAC1 axis that maintains ER–mitochondrial Ca²⁺ homeostasis in acute kidney injury; SERCA2 loss drives mitochondrial Ca²⁺ overload, oxidative stress and ferroptosis (*70*). Consistent with our spermatocyte results, this renal work supports a conserved function of SERCA2-dependent iron metabolism in Ca²⁺ homeostasis. Still, it failed to define the precise iron metabolic node regulated by Ca²⁺ and ascribed Ca²⁺ overload-driven ferroptosis to mitochondrial dysfunction. Profiling iron uptake, trafficking, storage, mobilization, utilization and export (*71, 72*), pinpoints iron storage and mobilization as key SERCA2-regulated nodes in our study; enhanced NCOA4–FTH1 ferritinophagy drives Fe²⁺ liberation (*73*). A recent study reported that Piezo1-triggered Ca²⁺ influx elicits comparable effects on the NCOA4-FTH1 interaction in chondrocytes, pointing to a potential conserved mechanism whereby elevated Ca^2+^ drives ferroptosis (*74*). In addition, Considering the NRF2–GPX4 axis functions as a central antioxidant defense (*75*) and our evidence for ROS-dependent ferroptosis in spermatocytes, we tested whether this protective cascade responds to SERCA2 loss. Intriguingly, the NRF2–GPX4 axis is functionally inactive. This uncoupling likely arises because Ca²⁺ dyshomeostasis disrupts upstream kinases such as PKA that are necessary for NRF2-dependent transcription (*76*). Finally, we further validated that ferroptosis represents the predominant mode of spermatocyte death in sKO mice. Fer-1 administration reverses ferroptotic features, ameliorates Ca²⁺ imbalance and rescues spermatocyte abundance. These data support a prospective therapeutic approach for male infertility caused by perturbed Ca²⁺–Fe²⁺ homeostasis. Consistent with prior work showing ferroptosis-based rescue of aging- or drug-triggered spermatogenic defects (*77, 78*).

Several limitations warrant consideration. Alterations in Ca²⁺-dependent kinase activity and phosphorylation of meiotic proteins REC8 and BRCA1 are correlative, and site-directed mutagenesis or genetic rescue is needed to define their causal contribution to meiosis. The direct molecular link between disrupted iron metabolism and core meiotic events (DSB repair, crossover formation) remains undefined. Furthermore, the contribution underlying RA-elicited non-genomic Ca²⁺ transients in spermatocytes awaits future investigation.

Collectively, this work highlights SERCA2 as an indispensable gatekeeper linking ER Ca²⁺ homeostasis to Fe²⁺ metabolism and ferroptosis in spermatocytes. The combinatorial use of chemical and genetically-encoded Ca^2+^ probes enables robust interrogation of meiotic Ca²⁺ homeostasis/signaling. Disruption of SERCA2-dependent ionic balance compromises meiotic DNA repair and recombination, activates NCOA4-FTH1-mediated ferritinophagy and suppresses the NRF2-GPX4 protective program, leading to spermatocyte ferroptosis and male sterility. Our findings uncover a non-nuclear regulatory cascade controlling meiosis and provide new mechanistic insights into ion-homeostasis-related male infertility.

## Methods

### Generation Serca2^fl/fl; Stra8Cre and Serca2^fl/fl; Stra8Cre; GCaMP6f/+ mice

Serca2^fl/+ mice carrying loxP sites flanking exons 7 and 8 of *Serca2* were generated and intercrossed to obtain Serca2^fl/fl mice. Germ cell–specific *Serca2* conditional knockout mice were generated by crossing Serca2^fl/fl mice with Stra8Cre transgenic mice (008208, The Jackson Laboratory, USA). Male Serca2^fl/fl; Stra8Cre mice were designated sKO, and Cre-negative Serca2^fl/fl littermates served as Ctrls. To generate Serca2^fl/fl; Stra8Cre; GCaMP6f/+ mice, GCaMP6f reporter mice were crossed with Serca2^fl/fl mice, and the resulting offspring were further bred to obtain Serca2^fl/fl; GCaMP6f/GCaMP6f mice. These mice were then crossed with Serca2^fl/+; Stra8Cre mice to obtain Serca2^fl/fl; Stra8Cre; GCaMP6f/+ offspring. All mice were housed under specific pathogen-free conditions. Animal experiments were approved by the Institutional Animal Ethics Committee of Nantong University and conducted in accordance with institutional guidelines (approval no. P20260228-083). Human testicular sections were obtained from the Affiliated Hospital of Nantong University. The use of human specimens was approved by the Ethics Committee of the Affiliated Hospital of Nantong University (approval no. 2026-K294-01) and complied with the Declaration of Helsinki. Written informed consent was obtained from all participants. Genomic DNA for mouse genotyping was extracted from tail tips. Briefly, a 2–3 mm tail tip was collected and lysed in 50 mM NaOH to isolate genomic DNA. PCR was performed to detect the Stra8-Cre transgene and the Serca2 floxed allele. The primer sequences used for genotyping are listed in Supplementary Table 12.

### Fertility test

Eight-week-old wild-type females were mated with Serca2^fl/fl; Stra8Cre male mice. Ctrl matings were set up under the same conditions. Fertility was assessed during 6 months of mating. In general, two females were housed with one male per cage. Vaginal plugs were checked every morning. The numbers of pregnant females and pups were recorded.

### H&E and IF

Testes and epididymides were fixed in 4% paraformaldehyde for 24–48 h, processed for paraffin embedding, and sectioned at 5 μm. H&E staining was conducted with a Servicebio kit (G1076, Servicebio, Beijing, China) following the manufacturer’s protocol. For IF, antigen retrieval (sodium citrate buffer, P0083, Beyotime, China), permeabilization (0.5% Triton X-100), blocking (10% goat serum), overnight primary antibody incubation (4 °C), and 1 h dark incubation with fluorescent secondary antibodies were performed sequentially. Sections were mounted with DAPI anti-fade medium (P0131, Beyotime) and imaged by fluorescence microscopy.

### Spermatocyte chromosome spreads

Spermatocyte chromosome spreads were prepared from freshly isolated mouse testes. Seminiferous tubules were incubated in HEB for 1 h, dispersed in 100 mM sucrose, and spread onto adhesive slides coated with 1% paraformaldehyde containing 1.5% Triton X-100. Chromosome spreads were incubated with primary antibodies, followed by the corresponding fluorophore-conjugated secondary antibodies. DNA was counterstained with DAPI, and images were acquired using a fluorescence microscope. Antibody details are provided in Supplementary Table 11.

### TUNEL staining

Apoptotic cells were detected using a TUNEL assay kit according to the manufacturer’s instructions (A113, Vazyme, China). Images were captured using a fluorescence microscope. The number of TUNEL-positive cells was used to assess the level of apoptosis in testicular tissue.

### IP and WB

Testicular tissues and cells were lysed in pre-chilled lysis buffer (78510, Thermo, USA) supplemented with protease inhibitors (87785, Thermo). Protein concentrations were determined using a BCA protein assay (P0009, Beyotime). For IP, equal amounts of total protein were incubated with the indicated specific antibody overnight at 4°C, followed by incubation with Protein A/G agarose beads for an additional 2–4 h (P2108, Beyotime). The resulting immune complexes were washed with lysis buffer, then boiled in SDS loading buffer for denaturation and subjected to subsequent WB. Equal amounts of protein were separated by SDS-PAGE and then transferred onto PVDF membranes. After blocking with 5% nonfat milk or 5% BSA for 1 h, the membranes were incubated with the indicated primary antibodies overnight at 4°C. After washing with TBST, the membranes were incubated with the corresponding secondary antibodies for 1 h at room temperature. The membranes were scanned using a confocal scanning system. Band intensities were quantified using ImageJ software.

### c-KIT-positive cell sorting, RNA isolation, RT-qPCR and RNA-seq bioinformatic analysis

c-KIT⁺ germ cells were isolated from P10 testes. Briefly, decapsulated testes were sequentially digested with collagenase IV and trypsin at 37 °C for 10 min. The cell suspension was filtered through a 70 μm cell strainer to eliminate undigested tissue and aggregates. After incubation with anti-CD117 antibody (PE-65054, Proteintech, China), c-KIT⁺ spermatogonia were enriched by flow cytometric sorting. Total RNA was extracted from testicular tissue using TRIzol (9108, TaKaRa, Japan). An appropriate amount of RNA was reverse transcribed into cDNA. Real-time quantitative PCR was performed using SYBR Green Master Mix (R323-01, Vazyme). The reaction conditions were set according to the manufacturer’s instructions. Relative gene expression was calculated using the 2^-ΔΔCt method and normalized to an internal reference gene, such as Actin. The primer sequences are listed in Supplementary Table 12. Only RNA samples passing quality criteria were used for sequencing. For library construction, poly(A) mRNA was enriched, fragmented and reverse-transcribed into cDNA, followed by end repair, A-tailing, adapter ligation and PCR amplification. Validated libraries were subjected to paired-end sequencing on an Illumina platform. Differentially expressed genes were identified using a standard bioinformatic pipeline. Genes with |log2 fold change| > 1 and adjusted *P* < 0.05 were considered significantly differentially expressed. These genes were further subjected to GO enrichment analysis and KEGG pathway analysis to identify their potential biological functions and related signaling pathways.

### Flow cytometric isolation of testicular germ cell populations

Testicular single-cell suspensions were prepared by sequential enzymatic digestion and stained with Hoechst 33342. The indicated spermatogenic populations were isolated by fluorescence-activated cell sorting according to Hoechst blue/red fluorescence, DNA content, and forward- and side-scatter properties, as described previously (*79, 80*). Sorted cells were immediately processed for RNA extraction and gene-expression analysis. The indicated populations, including spermatogonia, PL, L, Z, P, D, secondary spermatocytes, round spermatids, elongating spermatids and spermatozoa, were collected separately.

### Cleavage under targets and tagmentation (CUT & Tag)-qPCR

CUT&Tag assays were performed using the Hyperactive Universal CUT&Tag Assay Kit (Vazyme, TD904) following the manufacturer’s protocol. Briefly, cells were captured with concanavalin A-coated magnetic beads, permeabilized with digitonin, and incubated with anti-NRF2 antibody (YA895, MCE, China) overnight at 4 °C. After sequential washes, secondary antibody was added and incubated for 1 h at room temperature, followed by incubation with pA/G-Tnp Pro transposase for 1 h. Tagmentation was carried out at 37 °C for 60 min. Genomic DNA was purified using DNA Extract Beads Pro and then subjected to quantitative PCR analysis. The primers used for the amplification of the immunoprecipitated DNA were listed in Supplementary Table 12.

### Proteomic, phosphoproteomic and targeted PRM validation analyses

Quantitative proteomic analysis was performed by Shanghai Bioprofile Technology Co., Ltd. using an Orbitrap Astral DIA workflow. Raw data were analyzed using DIA-NN 1.8.1 against the UniProt Mus musculus database, as previously described (*81*). Proteins with a fold change >1.2 or <0.83 and *P* <0.05 were considered differentially abundant. For phosphoproteomics, digested peptides were enriched for phosphopeptides and analysed by LC-MS/MS. Differentially phosphorylated sites and proteins were screened using predefined cut-offs. For PRM validation, phosphopeptides were enriched (Fe-NTA kit, A32992, Thermo) and measured by LC–PRM/MS on a Stellar mass spectrometer (Thermo). Data were processed in Skyline-daily. Relative phosphopeptide abundance was calculated from summed peak areas of 3–5 selected fragment ions and normalized to each sample’s average base peak intensity.

### PLA

PLA was performed to detect the interaction between target proteins in testicular tissue using the Duolink™ In Situ Red Starter Kit Mouse/Rabbit (DUO92101, Sigma-Aldrich, USA) according to the manufacturer’s instructions. Briefly, testicular sections were blocked with the blocking solution provided in the kit at 37°C for 1 h and then incubated overnight at 4°C with two primary antibodies. The sections were incubated with the corresponding PLA probes at 37°C for 1 h. Ligation and rolling-circle amplification were then performed sequentially. PLA-positive signals appeared as discrete red fluorescent dots, indicating close proximity between the two target proteins in the tissue. The images were acquired using a laser scanning confocal microscope.

### Transmission electron microscopy (TEM)

TEM was performed to examine ultrastructural alterations in mouse testicular tissue. Fresh testicular tissues were cut into approximately 1 mm³ pieces and immediately fixed in 2.5% glutaraldehyde at 4°C overnight. After rinsing with phosphate buffer, the samples were post-fixed in 1% osmium tetroxide. Ultrathin sections were prepared and subsequently double-stained with uranyl acetate and lead citrate. Images were finally acquired using a transmission electron microscope.

### Ca²⁺ concentration measurements

Freshly isolated testicular cells were prepared as described above. Basal and stimulus-evoked Ca²⁺ concentrations were assessed using chemical indicators or the genetically encoded Ca²⁺ indicator GCaMP6f.

Flow cytometric analysis of intracellular Ca²⁺: Basal cytosolic Ca²⁺ concentration was measured using Indo-1 AM (21030, AAT Bioquest, USA) or Calbryte 520 AM (20651, AAT Bioquest). Cells were incubated with the corresponding indicator for 30 min. Indo-1 fluorescence was expressed as the F400/F480 ratio, whereas Calbryte 520 fluorescence was quantified as mean fluorescence intensity at 488 nm. Basal Ca²⁺ was assessed in c-KIT⁺ cells and Hoechst-gated germ cell subsets: differentiating spermatogonia, PL, L/Z and P spermatocytes. Cell sorting and population identification were performed as described above under “*Flow cytometric isolation of testicular germ cell populations”* and “*c-KIT-positive cell sorting”*.

Single-cell Ca²⁺ imaging: The cells were seeded onto poly-L-lysine-coated culture dishes. Basal cytosolic, ER-associated and mitochondria-associated Ca²⁺ signals were measured using Fura-10 AM (21114, AAT Bioquest), Fluo-5N AM (20566, AAT Bioquest) and Rhod-2 AM (HY-D0989, MCE), respectively, following the manufacturer’s instructions. For stimulus-evoked Ca²⁺ imaging, cells were loaded with Calbryte 520 AM and baseline fluorescence was recorded before addition of Tg (HY-13433, MCE), Ion (HY-13434, MCE) or RA. Cytosolic Ca²⁺ signals in germ cells from GCaMP6f-expressing mice were recorded using the same imaging and stimulation procedures. Time-lapse images were acquired at 37°C, using the stimulus concentrations and application times indicated in the figures. The acquired images were quantitatively analyzed using ImageJ software, and intracellular Ca²⁺ levels were expressed as single-cell fluorescence intensity or changes in fluorescence signals. Pachytene spermatocytes were identified from the corresponding bright-field images based on their large, spherical morphology and a cell diameter greater than 14 μm (*82*).

Microplate-based Ca²⁺ measurement: Freshly isolated testicular cells were loaded with the specified dye. The cells were transferred to black, clear-bottom 96-well plates. Baseline fluorescence was measured using a fluorescence microplate reader. Tg and Ion were then added and fluorescence was monitored over time. For measurement of ER Ca^2+^ and SOCE, cell suspension was supplemented with 2 mM final concentration of EGTA. Baseline fluorescence was recorded, followed by rapid addition of Tg to a final concentration of 5 μM. After a further recording period, CaCl₂ was rapidly added to a final concentration of 2 mM. Samples were promptly mixed, and fluorescence recording was continued.

Fluorescence analysis: Single-cell fluorescence was quantified using ImageJ by defining individual cells as regions of interest. Basal Ca²⁺ signals were reported as fluorescence intensity or the corresponding ratiometric readout. For Calbryte 520 AM and GCaMP6f recordings, stimulus-evoked responses were expressed as ΔF/F₀(%) = [(Fₜ − F₀)/F₀] × 100, where F₀ was the mean fluorescence during the predefined prestimulation period and Fₜ was the fluorescence at each time point. Response amplitudes were quantified using peak ΔF/F₀. Acquisition and analysis settings were kept consistent between genotypes within each assay.

### Detection of ferroptosis-related Indicators

Freshly prepared testicular single-cell suspensions were incubated with the fluorescent probes working solution according to the manufacturer’s instructions. After incubation, the cells were analyzed detected by flow cytometry and fluorescence microscopy. All data were analyzed using FlowJo software or ImageJ. Intracellular GSH, lipid peroxidation, ROS and Fe²⁺ were assessed using the corresponding fluorescent probes or assay kits (S1087S, Beyotime; S0043S, Beyotime; GY01698W48, Geruisi, China; F374, Dojindo, Japan, respectively). Mitochondrial membrane potential was measured using a JC-1 assay kit. SOD activity and MDA content were determined using commercial assay kits (G0101W48 and G0109W, Geruisi, respectively) according to the manufacturer’ s instructions.

### Fer-1 rescue experiments

Fer-1 (HY-100579, MCE) was administered intraperitoneally at 2 mg/kg once daily to mice from P10 to P20. Ctrl and sKO mice received an equal volume of vehicle. Mice were euthanized 24 h after the last injection, and testes were harvested immediately. Histomorphology, spermatocyte development, and Ca²⁺ levels and ferroptosis-associated markers were examined to assess rescue effects.

### Quantification and statistical analysis

Data are presented as mean ± SEM otherwise noted in the figure legends. Statistical analyses were performed using GraphPad Prism 10. Unless otherwise stated, two-tailed unpaired Student’s *t*-test was applied for two-group comparisons. Sample sizes and the definitions of *n* are provided in the corresponding figure legends. Statistical significance is indicated as follows: ns, not significant; \**P* < 0.05; \*\**P* < 0.01; \*\*\**P* < 0.001.

## Data availability

The RNA-seq data from this study were deposited in the Genome Sequence Archive (GSA) of the National Genomics Data Center (NGDC), China National Center for Bioinformation, under accession CRA053860. Mass spectrometry-based proteomic and phosphoproteomic data were deposited in OMIX (NGDC) under accession OMIX023246. All data supporting the conclusions of this study are available within the article and its Supplementary Materials.

## Acknowledgements

We gratefully acknowledge the Flow Cytometry Core Facility of Nantong University College of Medicine and Affiliated Hospital of Nantong University, as well as its staff members (Dr. Lirong, Yi and Dr. Shiwen Ni), for their technical support.

## Author contributions

Conceptualization: S.D., X.H.Z., and X.N.Z. Methodology: S.D., H.W., A.L., Y.Z., X.W., X.H.Z., and X.N.Z. Investigation: S.D., H.W., A.L., Y.Z., J.Y., M.Z., L.W., and Q.W. Formal analysis: S.D. Validation: S.D., H.W., A.L., and Y.Z. Data curation: S.D. Visualization: S.D. Resources: X.W., X.H.Z., and X.N.Z. Funding acquisition: X.H.Z., and X.N.Z. Project administration: X.H.Z. and X.N.Z. Supervision: X.H.Z., and X.N.Z. Writing—original draft: S.D. and X.N.Z. Writing—review and editing: S.D., X.W., X.H.Z., and X.N.Z. All authors reviewed and approved the final manuscript.

---

**Supplementary Fig. 1:**
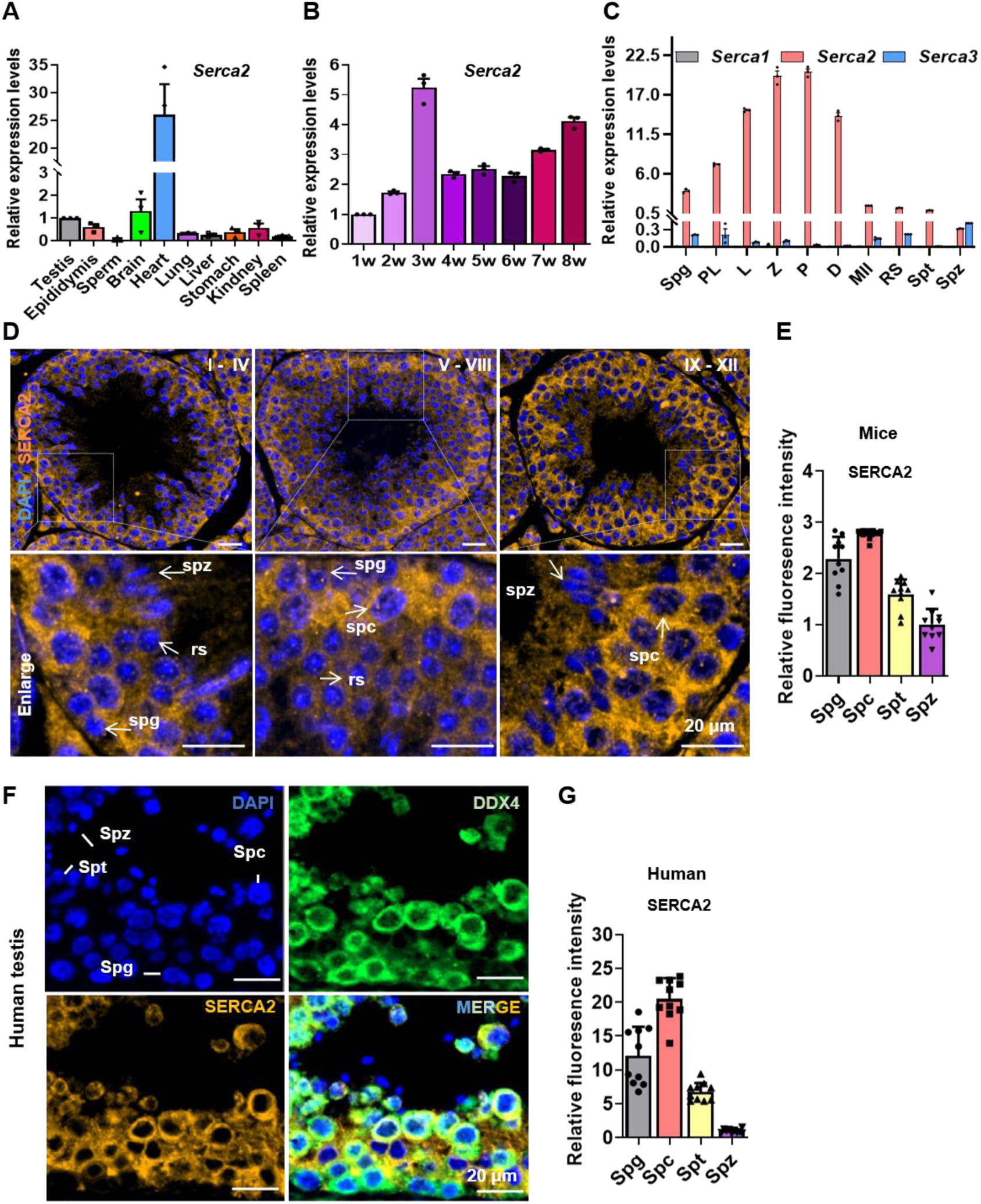
SERCA2 shows a spermatocyte-enriched expression pattern in human and mouse testes. A, Relative Serca2 mRNA levels in adult mouse tissues (*n* = 3). B, Relative Serca2 mRNA levels in mouse testes from 1 to 8 weeks of age (*n* = 3). C, Relative expression of Serca1, Serca2 and Serca3 in different types of spermatogenic cells (*n* = 3). D, E, Representative immunofluorescence images of SERCA2 in adult mouse seminiferous tubules at stages I to IV, V to VIII, and IX to XII and quantification of relative SERCA2 fluorescence intensity in Spg, Spc, Spt, and Spz (n=10 cells). Boxed regions are shown at higher magnification below. Nuclei were counterstained with DAPI. (F, G) Representative immunofluorescence images of SERCA2 and DDX4 in a human testis section and quantification of relative SERCA2 fluorescence intensity in Spg, Spc, Spt, and Spz (n=10 cells). Spg, spermatogonia; PL, preleptotene; L, leptotene; Z, zygotene; P, pachytene; D, diplotene; MII, metaphase II; Spc, spermatocytes; Spt, spermatids; Spz, spermatozoa. Data are presented as mean ± SEM.

**Supplementary Fig. 2:**
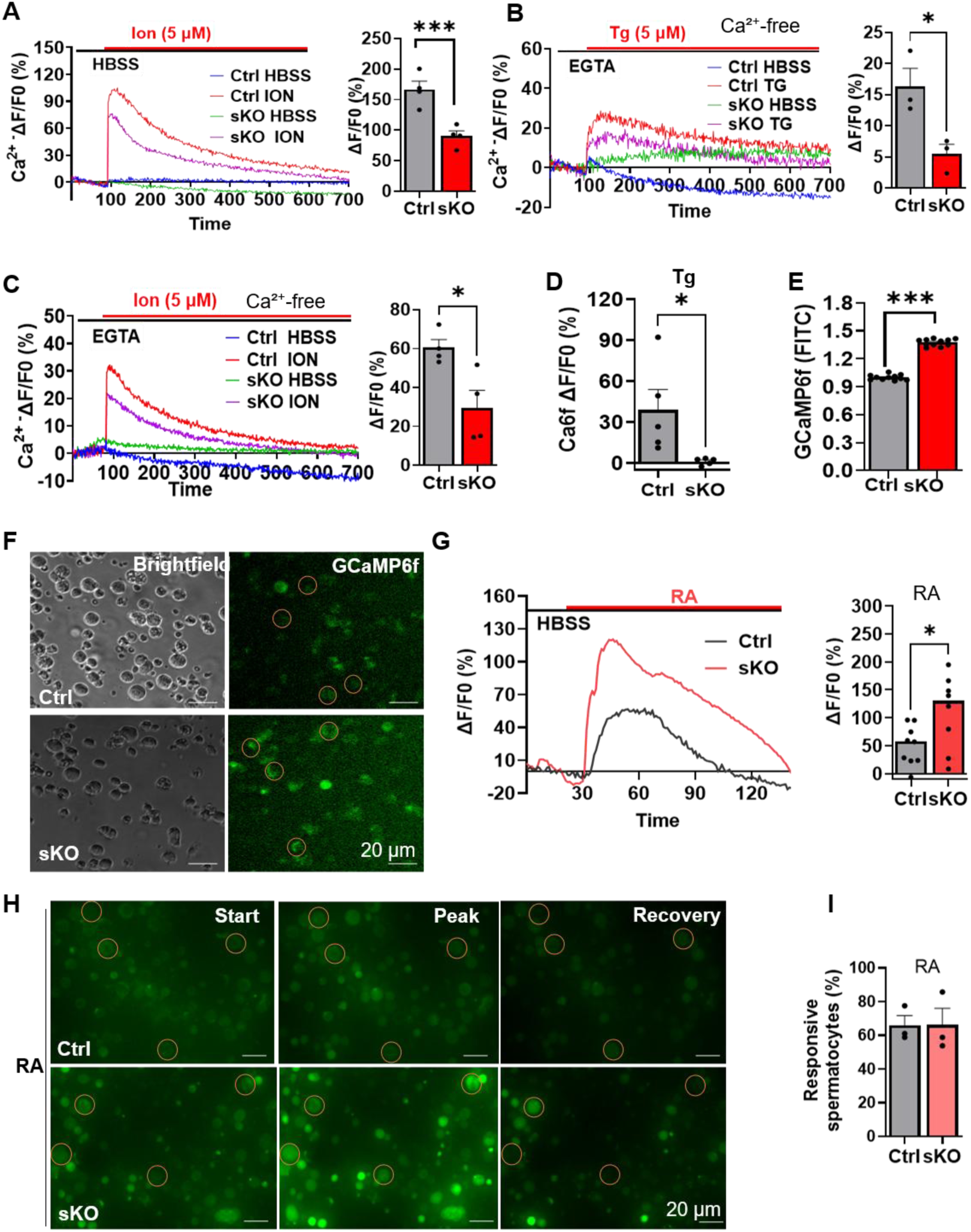
Assessing SERCA2-mediated Ca²⁺ homeostasis with chemical probes and GCaMPf6 in spermatocytes. A, Ca²⁺ responses to Ion in P14 Ctrl and sKO testicular cells under extracellular Ca²⁺-containing (n=4). B, C, Ca²⁺ responses to Tg (B) or Ion (C) in P14 testicular cells under Ca²⁺-free conditions, measured using a microplate reader. Quantification of maximal ΔF/F₀ is shown on the right. B, *n =* 3; C, *n =* 4. D, Tg-evoked Ca²⁺ responses measured using GCaMP6f (n=5). E, F, Representative bright-field and GCaMP6f fluorescence images and quantification of basal Ca²⁺ signals in Ctrl and sKO spermatocytes. Orange circles indicate spermatocytes (n=29 cells). G, Representative Ca²⁺ response curves to retinoic acid (RA) in Ctrl and sKO spermatocytes by single-cell Ca²⁺ imaging (left) and quantification of peak ΔF/F₀ (right) (Ctrl, n=9; sKO, n=8). H, Representative fluorescence images before stimulation (Start), at the response peak (Peak) and during recovery following RA addition. Orange circles indicate spermatocytes. I, The fraction of spermatocytes exhibiting Ca²⁺ responses upon RA stimulation (n=3). Data are presented as mean ± SEM.

**Supplementary Fig. 3:**
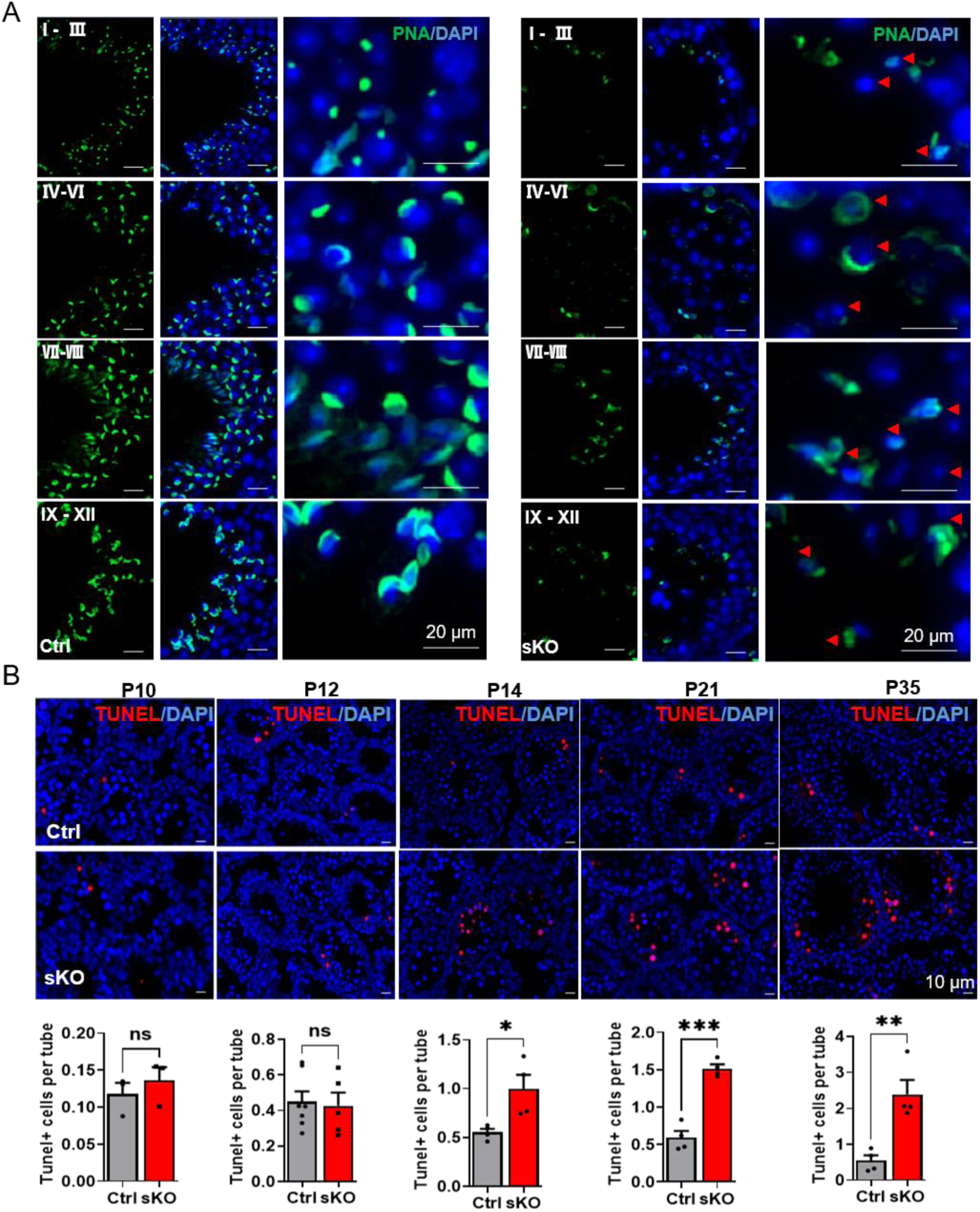
Serca2 deletion increases germ cell apoptosis and disrupts spermatogenic progression. A, PNA staining of P56 Ctrl and sKO testis sections at the indicated stages of the seminiferous epithelial cycle. Boxed regions are shown at higher magnification. Red arrowheads indicate abnormal spermatids in sKO testes. B, Representative TUNEL staining of testis sections from Ctrl and sKO mice at P10 (n=3), P12(Ctrl, n=7; sKO, n=5), P14 (n=4), P21 (n=4) and P35 (n=4), and quantification of TUNEL-positive cells per seminiferous tubule. Data are presented as mean ± SEM.

**Supplementary Fig. 4:**
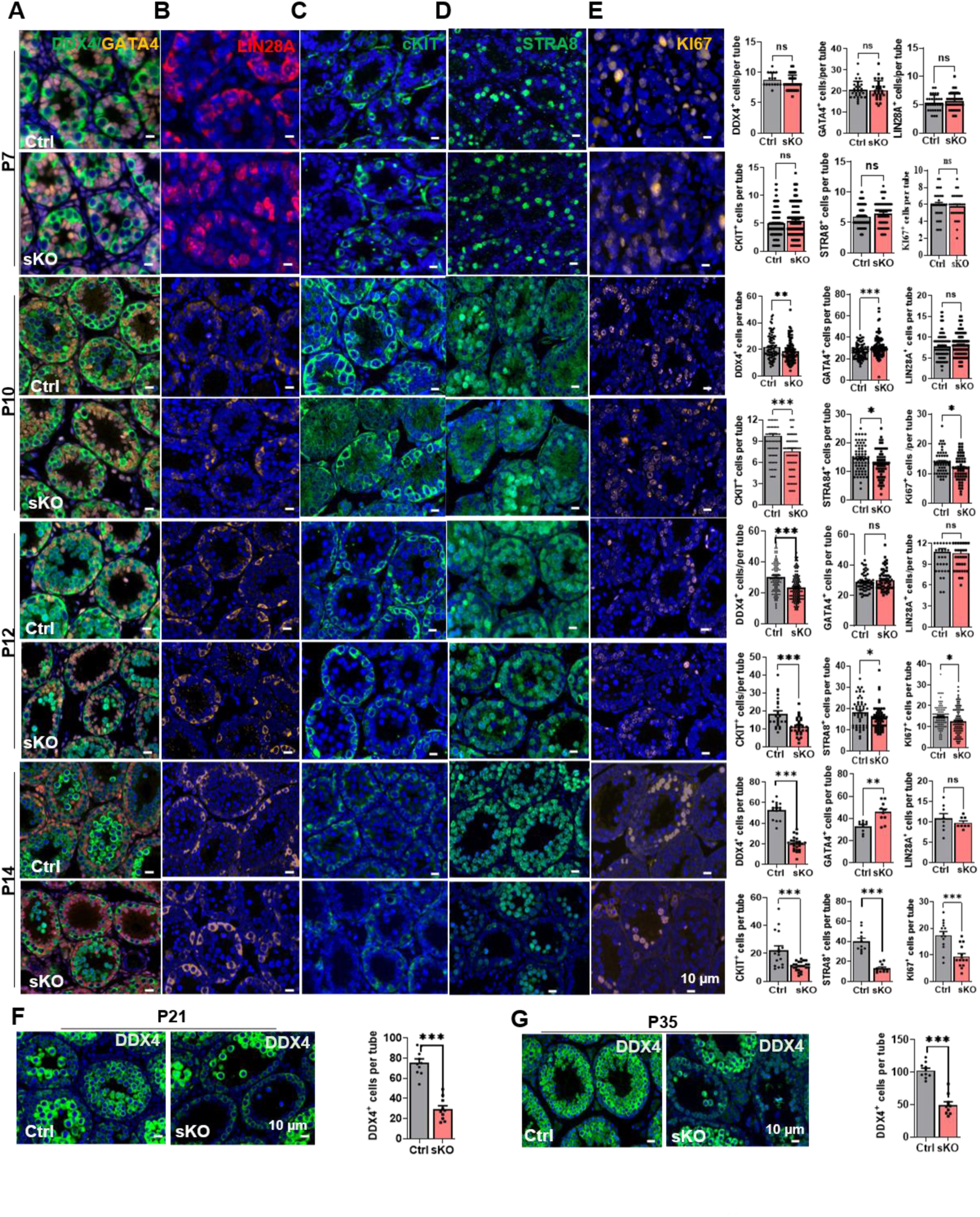
SERCA2 deficiency results in developmental defects and progressive loss of spermatocytes. A–E, Immunofluorescence staining of DDX4/GATA4 (A), LIN28 (B), c-KIT (C), STRA8 (D) and KI67 (E) in Ctrl and sKO testes at P7, P10, P12 and P14, with the corresponding quantification shown on the right. F, G, DDX4 staining and quantification in Ctrl and sKO testes at P21 (F) and P35 (G).

**Supplementary Fig. 5:**
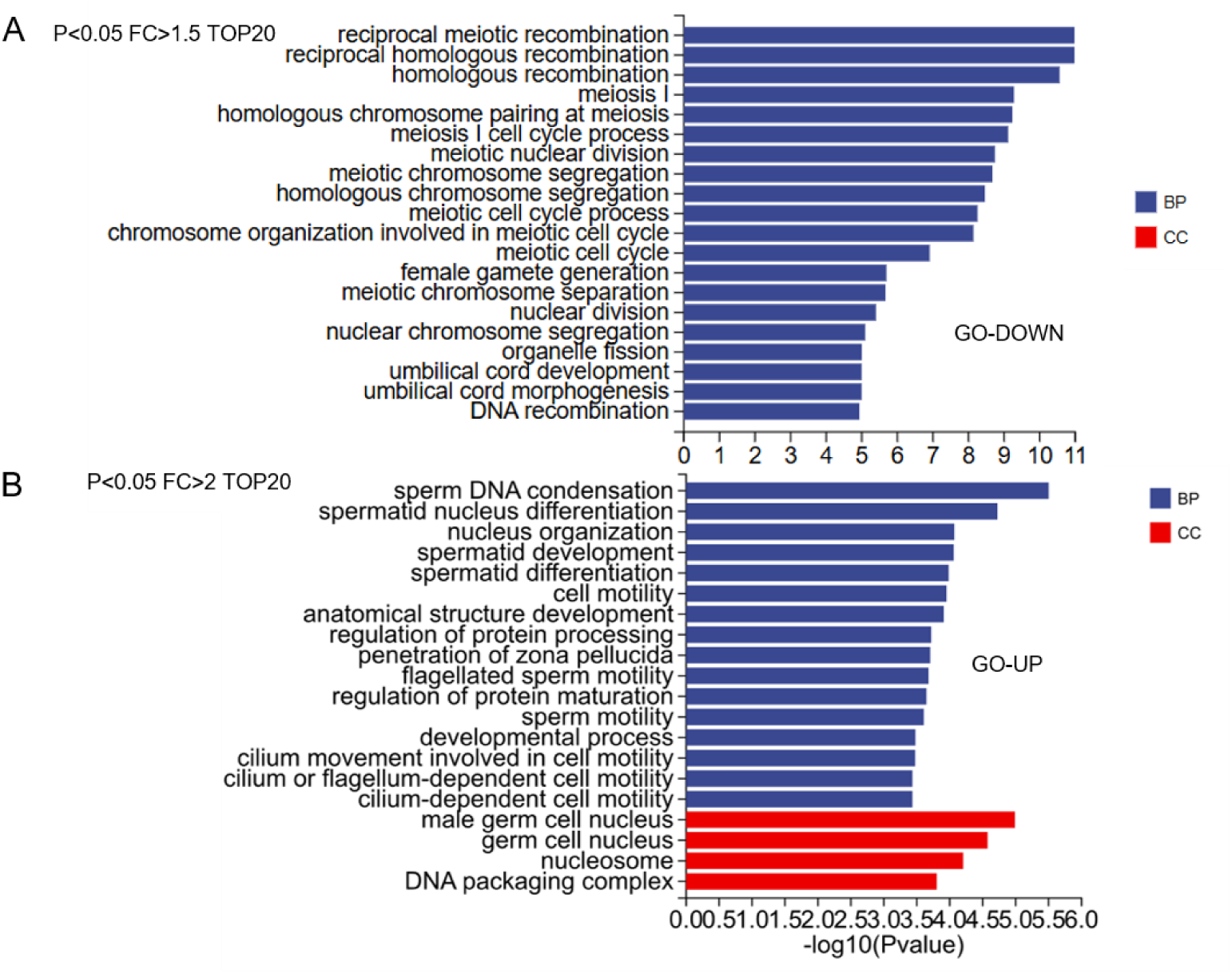
Gene Ontology (GO) enrichment analysis of differentially expressed genes in SERCA2-deficient testes. A, B, Top 20 GO terms enriched among upregulated (A) and downregulated (B) genes in P14 sKO testes relative to Ctrl testes. Differentially expressed genes were identified using *P* < 0.05 and a 1.5 and 2-fold change cutoff.

**Supplementary Fig. 6:**
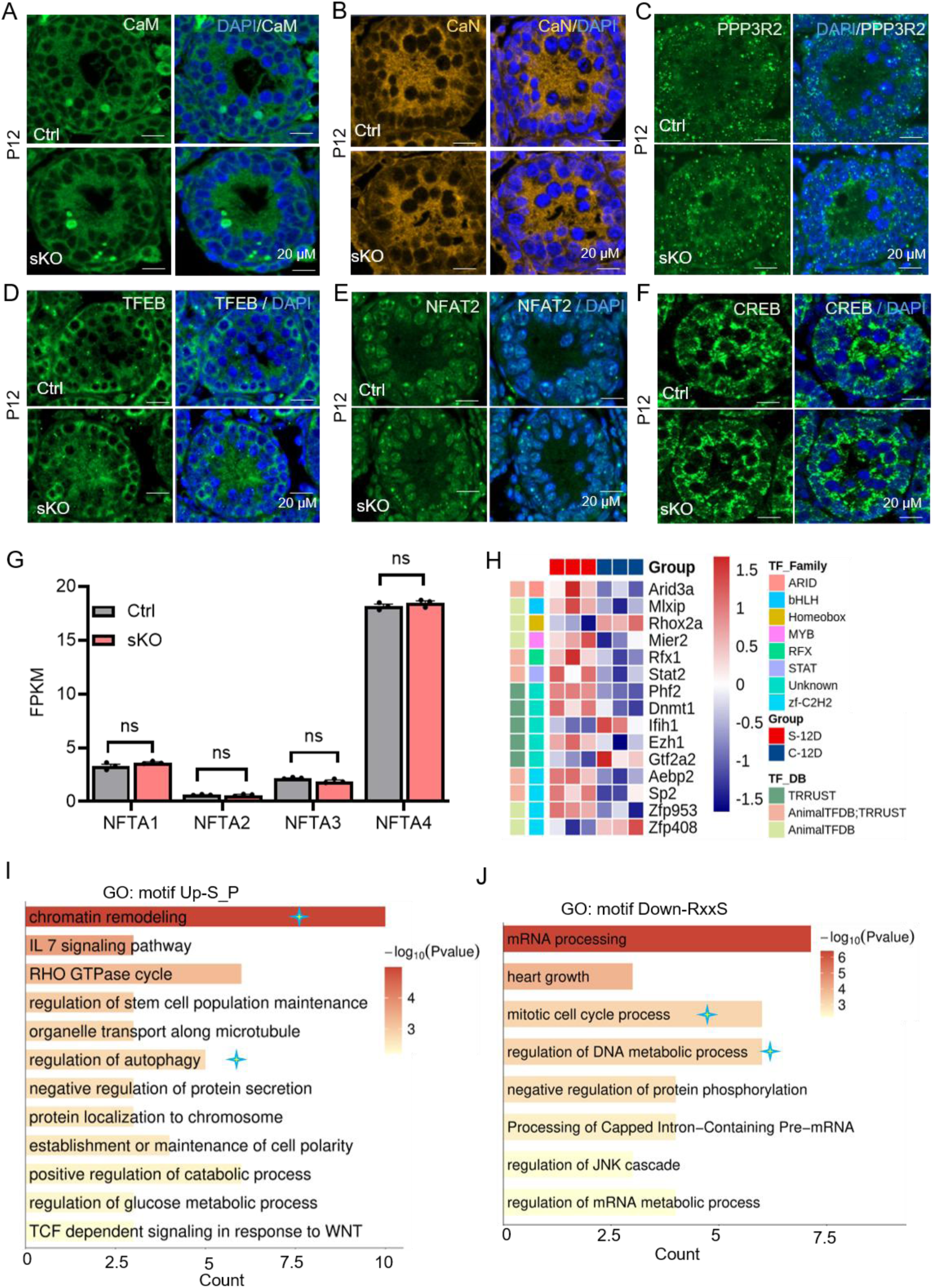
Analysis of kinase-substrate-associated proteins, transcription factors and phosphorylation motifs in SERCA2-deficient testes. A-C, Representative immunofluorescence images of calmodulin (CaM; A), calcineurin (CaN; B), PPP3R2 (C). D-G, TFEB (D), NFAT2 (E) and CREB (F) in P12 Ctrl and sKO testis sections. Nuclei were counterstained with DAPI. G, Transcript levels (FPKM) of the indicated NFAT family members in P12 Ctrl and sKO testes, determined by RNA-seq. H, Heatmap showing the relative abundance of differentially expressed transcription factors in P12 Ctrl and sKO testes. Annotations indicate sample groups, transcription factor families and source databases. I, J, GO enrichment analysis of proteins containing upregulated phosphorylation sites with an SP motif (left) and downregulated phosphorylation sites with RxxS (right).

**Supplementary Fig. 7:**
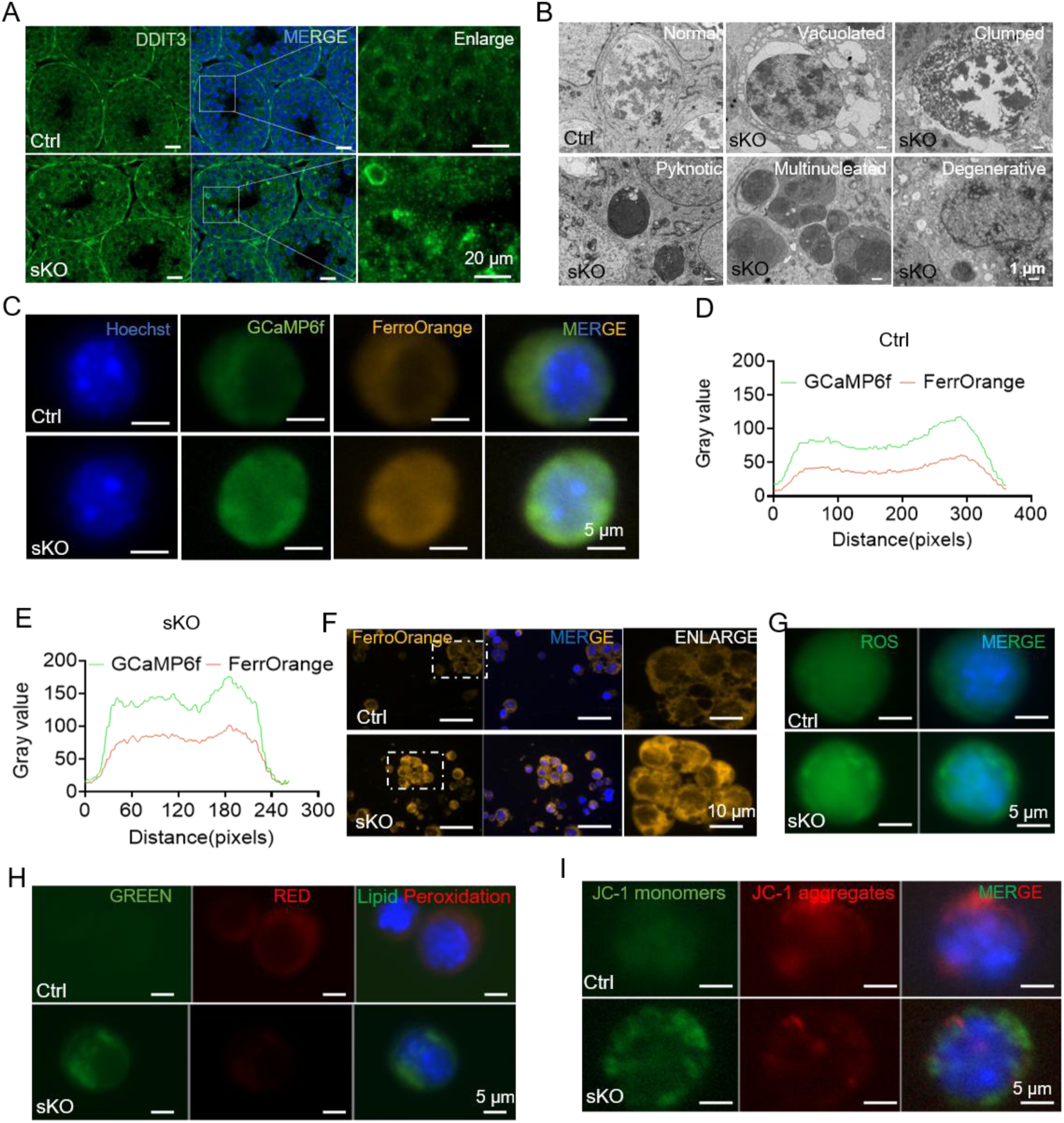
ER stress, cellular damage and ferroptosis-related alterations in SERCA2-deficient testes. A, Representative immunofluorescence images of DDIT3 in Ctrl and sKO testis sections. Boxed regions are shown at higher magnification on the right. B, Representative transmission electron micrographs of Ctrl and sKO spermatocytes, showing normal ultrastructure in Ctrl cells and vacuolization, chromatin clumping, nuclear pyknosis, multinucleation and degenerative changes in sKO cells. C–E, Representative GCaMP6f and FerroOrange fluorescence images of Ctrl and sKO spermatocytes (C), with corresponding fluorescence intensity profiles in Ctrl (D) and sKO (E) cells. Nuclei were counterstained with Hoechst 33342. F, Representative FerroOrange fluorescence images of Ctrl and sKO spermatocytes. Boxed regions are shown at higher magnification on the right. G, Representative fluorescence images of ROS in Ctrl and sKO spermatocytes. H, Representative fluorescence images of lipid peroxidation in Ctrl and sKO spermatocytes, showing green and red fluorescence channels and merged images. I, Representative JC-1 fluorescence images assessing mitochondrial membrane potential in Ctrl and sKO spermatocytes. JC-1 monomers and aggregates are shown in green and red, respectively.

